# The transcription factor network governing *Candida albicans* CNS infection reveals target organ-distinct functions of canonical virulence regulators

**DOI:** 10.64898/2026.12.18.775171

**Authors:** Rohan S. Wakade, Tomye Ollinger, Norma V. Solis, Destani Sanchez, Laura C. Ristow, Juraj Kramara, Sarah R. Beattie, Melanie Wellington, Scott G. Filler, Damian J. Krysan

**Affiliations:** Department of Pediatrics, Carver College of Medicine, University of Iowa, Iowa City IA; Division of Infectious Diseases, Lundquist Institute for Biomedical Innovation a Harbor-UCLA Medical Center, Torrance, CA; Department of Medicine, David Geffen School of Medicine at UCLA, Los Angeles, CA; Department of Molecular Physiology and Biophysics, Carver College of Medicine, University of Iowa, Iowa City, IA

## Abstract

*Candida albicans* is one of the most common causes of human mycosis and can affect a wide range of organ systems including liver, spleen, kidney, eye, and brain during disseminated infection. The majority of our knowledge of the mechanisms governing *C. albicans* dissemination has come from studies of its ability to infect the kidney in mouse models. To expand this knowledge base, we developed a mouse model that improves our ability to study *C. albicans* brain dissemination through the use of a mouse strain with a reduced ability to clear *C. albicans* from the brain because it lacks the interleukin 1 receptor. Using this model, we screened a large library of *C. albicans* transcription factor deletion mutants with a pooled competitive fitness assay to identify 44 transcription factor mutants with reduced fitness in either the brain (10), kidney (5), or both (29). From the set of transcription factor mutants with reduced fitness only in the brain, we found that the regulation of glycolytic metabolism was dependent only on Tye7 in the brain whereas in the kidney it is redundant with Gal4. The biofilm regulator Bcr1 governs initial brain infection through its regulation of a second transcription factor, Ahr1. Our characterization of the role of two canonical regulators of hyphal morphogenesis, Efg1 and Flo8, revealed that they play distinct roles in the brain but similar roles in the kidney. Finally, we show that the Efg1/Flo8 target gene *ECE1* (candidalysin), is dispensable for *C. albicans* dissemination to the kidney and brain, indicating that mechanisms other than hyphae-associated damage must make significant contributions to the ability of *C. albicans* to disseminate to these target organs.

**Importance:** *Candida albicans* is one of the most common human fungal pathogens and causes infections of multiple organs in humans by dissemination through the bloodstream. To date, our experimental models have largely focused on kidney infections. This work compared the ability of a large set of transcription factor mutants to infect the brain and the kidney. This data revealed that multiple transcription factors have effects on brain but not kidney and vice-versa which could be why *C. albicans* can affect a wide range of organs. In addition, the widely studied *C. albicans* virulence trait, hypha formation, as well as the toxin candidalysin are largely dispensable for dissemination to either kidney or brain, implying that other mechanisms and effectors mediate this critical part of *C. albicans* pathobiology.

## Introduction

*Candida albicans* is one of the most common causes of human fungal disease and affects in a broad range of anatomic sites including skin, mucosal surfaces, the bloodstream, and deep organ such as spleen, liver, and kidney (1, 2). Like other human fungal pathogens such as *Cryptococcus*, *Aspergillus*, *Histoplasma* and *Coccidioides*, *C. albicans* can also infect the brain and meninges (3). However, this manifestation of candidiasis occurs in very specific sets of patients; premature infants and patients with inborn errors of innate immunity. In premature infants, CNS candidal infection is particularly devastating with high mortality and nearly universal neurodevelopmental sequelae in survivors (4). In comparison to similarly-aged infants with bacterial CNS infections, the rate of neurodevelopmental deficits resulting from CNS candidal infection is also higher (4).

In contrast, patients with inborn errors of immunity involving mutations in <u>Ca</u>spase <u>R</u>ecruitment <u>D</u>omain 9 (CARD9) develop chronic candidal CNS infections (3, 5, 6). CARD9 leads to activation of the NLRP3 inflammasome, secretion of IL1-β and CXCL1, and ultimately leads to recruitment of neutrophils to the CNS (7, 8). Mutations in these components lead to reduced clearance of *C. albicans* from the CNS in mouse models. The secreted *C. albicans* toxin candidalysin (encoded by *ECE1*) plays an important role in activating the NLRP3-IL1β-CXCL1 pathway and *ece1*ΔΔ mutants fail to trigger neutrophil recruitment to infected mouse brains (8, 9). However, we have relatively limited information regarding other fungal factors that contribute to *C. albicans* brain infection, particularly relative to other target organs such as the kidney.

In contrast, CNS candidiasis is almost never observed in older children or adults even in the setting of prolonged neutropenia and candidemia (3). Liu et al. found that mutants with increased expression of adhesin/invasins Als3 and Ssa2 establish higher fungal burden in the brain compared to wild type strains (10). Deletion of *ALS3* did not affect fungal brain burden while a deletion mutant of *SSA2* also showed reduced fungal burden in the brain (10). More recently, secreted aspartyl proteases (SAPs) have been found to contribute to the ability of *C. albicans* to breech the blood-brain-barrier (BBB), possibly through disruption of tight junctions (8, 11). Of the multiple members of the SAP gene family, Sap2 and Sap5 appear to play particularly important roles in that process (8, 11). The ability to directly disrupt or damage the BBB may not be the only mechanism by which *C. albicans* can access the brain. Based on studies of other neurotropic fungi such as *C. neoformans*, endocytosis, transcytosis, and Trojan-Horse mechanisms seem likely to contribute as well (12).

We were interested in further exploring the pathogen factors that contribute to the ability of *C. albicans* to infect the brain. This interest was driven by the following considerations. First, the previously reported mechanisms have important but partial effects on the ability of *C. albicans* to infect the CNS, suggesting additional genes and/or pathways are likely to play roles in this process. Second, the factors identified to this point also have roles in the infection of other target organs such as the kidney. We, therefore, hypothesized that there may be genes and pathways that have niche or specific effects unique to CNS infection.

We, therefore, designed a moderate throughput screening strategy to identify mutants with altered CNS fitness and used it to systematically screen the Homann Library of bar-coded transcription factor (TF) deletion mutants (13, 14). Our approach was based on infections of mice lacking the IL-1 receptor (*il1r^-/-^*) to; 1) establish a higher fungal burden in the brain and 2) stabilize that fungal burden over the time by reducing CARD9/IL1-mediated clearance from the brain. The higher fungal burden allowed us to use larger mutant pools than would be possible wild type mice and, thereby, improved throughput. By reducing immune-mediated clearance, competitive fitness should be a function of the mutant’s ability to establish infection and replicate within the brain. As a trade-off, we reduced our ability to detect mutants with altered interactions with the immune system and, thereby, clearance. Conceptually, our use of *il1r^-/-^* mice is analogous to using *il17*^-/-^mice to study the pathogenesis of oropharyngeal candidiasis because WT mice clear *C. albicans* from the oral cavity over a similar time-frame (15).

We identified 44 mutants with reduced fitness in either the brain, kidney or both during disseminated infection; 10 TF mutants had reduced fitness during brain infection but not kidney infection while 5 TF mutants were less fit only in the kidney. Detailed analysis of the glucose regulators Gal4/Tye7, the regulator of adhesin expression Bcr1, and the hyphae associated TFs Flo8/Efg1 revealed important differences in their functions during brain and kidney infection. As such, this work highlights the niche specific functions of virulence-associated regulators and provides new insights into the role of canonical transcriptional regulators in *C. albicans* pathogenesis.

## Results

### Identification of transcription factors that affect brain and kidney competitive fitness during disseminated candidal infection

BL/6 and *il1r*^-/-^ mice were infected with *C. albicans* reference strain SN250 by lateral tail vein injection. SN250 (WT, hereafter) is a derivative of SC5314 that is the reference of publicly available *C. albicans* deletion mutant sets and has been extensively used to study *C. albicans* pathogenesis (13, 14, 16). The animals were sacrificed at 48hr post-infection; beyond this time point, we observed significant mortality (Fig. S1). The brain and kidney burdens were determined by quantitative plating. Consistent with previously reported data (8, 9), the fungal burden was significantly elevated in the brain tissue of *il1r*^-/-^ mice (Fig. 1A). In contrast, no statistically significant difference was observed in the kidney fungal burden (Fig. 1B). This suggests that at this time point the IL1 axis plays a more important role in controlling *C. albicans* infection in the brain compared to the kidney. The data also confirms our hypothesis that the *il1r*^-/-^ mice model may establish brain fungal burden levels similar to that observed in the kidney during infection of immunocompetent BL/6 mice.

**Figure 1.**
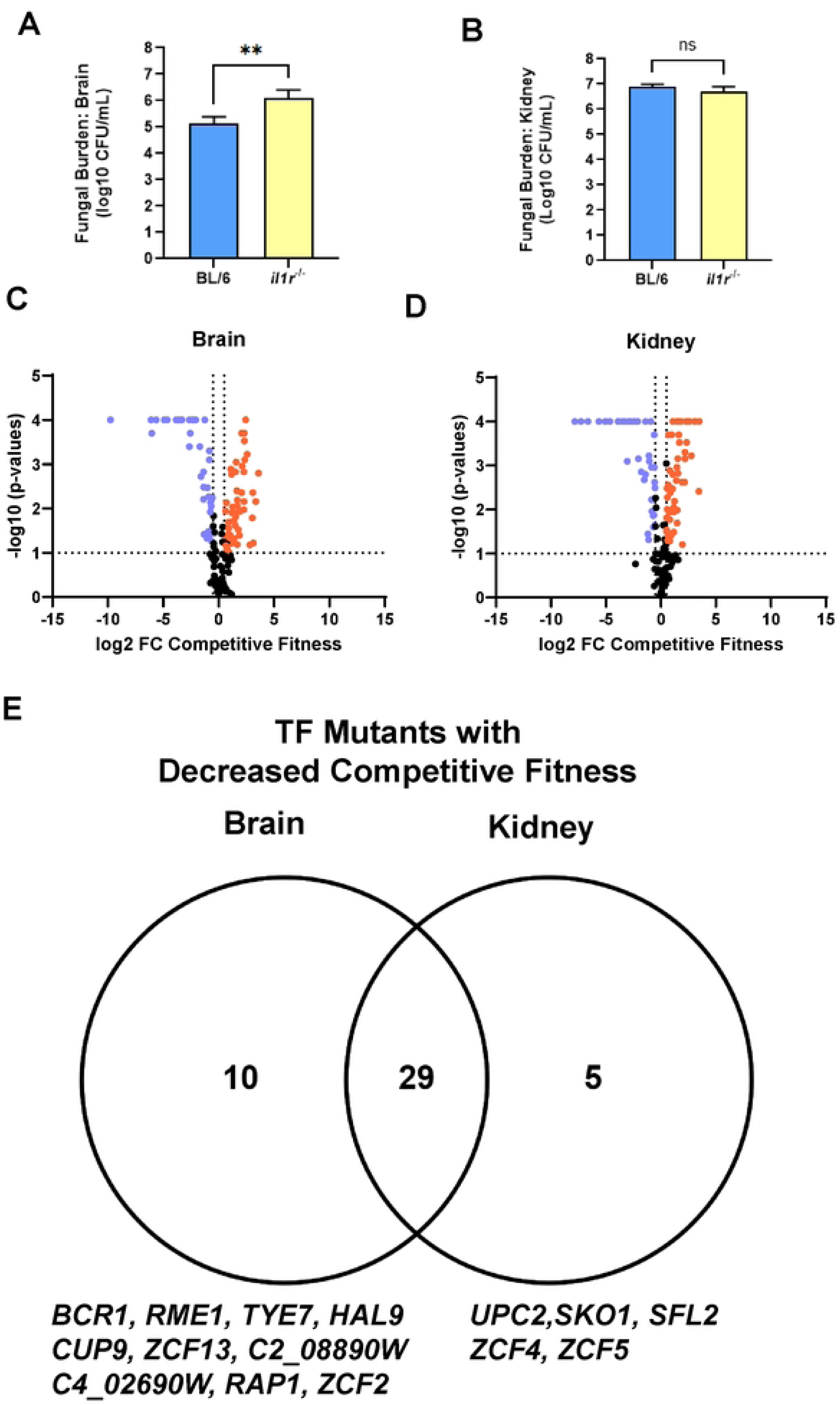
Competitive fitness screen of transcription factor deletion mutants in a model of disseminated candidiasis using *il1r*^-/-^ mice. The fungal burden of BL6 and *il1r*^-/-^ mice (n=5) 48hr after infection with WT *C. albicans* in the brain (A) and kidney (B); ** p = 0.0013; unpaired t test; ns = p >0.05. Volcano plots of competitive fitness data in brain (C) and kidney (D); each dot is a transcription factor mutant. Purple dots have reduced fitness and red have increased fitness (≤0.6 and ≥ 1.6 fold change from inoculum, adjusted p <0.05, Benjamini-Hochberg); black dots indicate mutants with no significant change in competitive fitness. E. Venn diagram depicting overlap between mutants with reduced competitive fitness in brain and kidney. The gene/ORF numbers for mutants with fitness defects only in the brain and only in the kidney are listed.

We screened the barcoded Homann TF mutant deletion collection (13) using the workflow outlined in Fig. S1 and pools of 15 TFs (3-4 mice/pool). To define mutants with altered fitness, we used a competitive fitness score (ratio of abundance in pool recovered from organ to inoculum) of less than 0.6 or greater than 1.6 and an adjusted p value (q) < 0.05 using the Benjamini-Hochberg method. Volcano plots showing the sets of mutants meeting these criteria for brain and kidney are shown in Fig. 1C&D, respectively. At total of 44 TF mutants showed reduced competitive fitness in either brain or kidney (Fig. 1C&D, see Table S1 for fitness data for each TF mutant). The majority of the mutants with reduced fitness displayed concordant phenotypes in the two organs (29/44) with 10 mutants less fit only in the brain (Table S1) and 5 mutants less fit in the kidney only (Fig. 1E, Table S1).

We retested 8 mutants with reduced fitness and 4 mutants with increased fitness in competition experiments with WT (Fig. S2A). For mutants with reduced fitness in the primary screen, 7/8 showed the same phenotype on re-testing. However, only 1/4 mutants with increased fitness in the primary screen showed the same phenotype in competition with WT (Fig. S2B). We suspect that the high false positive rate for mutants with increased fitness in the primary screen is due to the small size of the pools leading to mutants with wild type fitness having increased abundance due to the large number of mutants with reduced fitness in each pool (4/pool on average). Consequently, we focused our follow-up studies on mutants with reduced fitness in the primary screen. Sixteen of the TFs with decreased *C. albicans* fitness during infection had not been linked previously with virulence or fitness defects in mouse models of disseminated candidiasis (Fig. S2C).

Of the 10 TF mutants with reduced fitness in the brain alone, we focused on two for follow up studies: Tye7, a regulator of glycolysis, and Bcr1, a regulator of cell surface proteins and adhesins. In addition, we explored further the role of two canonical regulators of *C. albicans* filamentation, Efg1 and Flo8, in CNS pathogenesis.

### Tye7 is the predominant transcriptional regulator of carbon in the brain but functions with Gal4 in the kidney

Tye7 and Gal4 are well-characterized regulators of central carbon metabolism gene expression in *C. albicans* (19). Tye7 is a basic Helix-Loop-Helix TF that binds to the promoters of glycolytic genes and induces their expression of in the presence of both fermentable and non-fermentable under in vitro conditions. Gal4 is a zinc cluster transcription factor that, despite its sequence similarity to the *S. cerevisiae* gene, does not regulate the expression of galactose-associated genes but rather contributes to the regulation of glycolytic gene expression (17). In contrast to Tye7, the importance of Gal4 appears to vary with the available carbon source; while it binds to the promoters of glycolytic genes, its contribution to their expression is generally weaker than that observed for Tye7 (18). Tye7 also regulates carbon metabolism genes involved in glycogen, trehalose, and glycerol metabolism whereas Gal4 regulates the expression of genes involved in the pyruvate dehydrogenase complex.

During infection, Askew et al. reported that deletion of both *TYE7* and *GAL4* led to reduced fungal burden and virulence (17); however, the fitness of each single mutant was not reported in that study. In the first competitive fitness screen of the Homann TF deletion library, Perez et al. found that Tye7 was required for GI colonization but not for kidney fitness (18), suggesting that the relative importance of Tye7 and Gal4 may vary based on the specific mammalian niche. Consistent with the findings of Perez et al. (18), neither the *tye7*ΔΔ nor the *gal4*ΔΔ mutant showed reduced fitness in the kidney (Table S1). However, the *tye7*ΔΔ mutant showed reduced fitness in the brain (Table S1; Fig. 2A), suggesting that Tye7 may be the dominant regulator of glycolysis in the brain. We also compared the fitness of the single *tye7*ΔΔ and *gal4*ΔΔ mutants to the *tye7*ΔΔ *gal4*ΔΔ mutant in both brain and kidney (Fig. 2A-C). The double mutant strain showed the same fitness defect as the *tye7*ΔΔ mutant in the brain, indicating Gal4 plays a negligible role during brain infection. In contrast and in keeping with the results reported by Askew et al. (17), the *tye7*ΔΔ *gal4*ΔΔ mutant (Fig. 2C) was less fit in the kidney compared to the fitness of the two single mutants (Fig. 2A&B).

**Figure 2.**
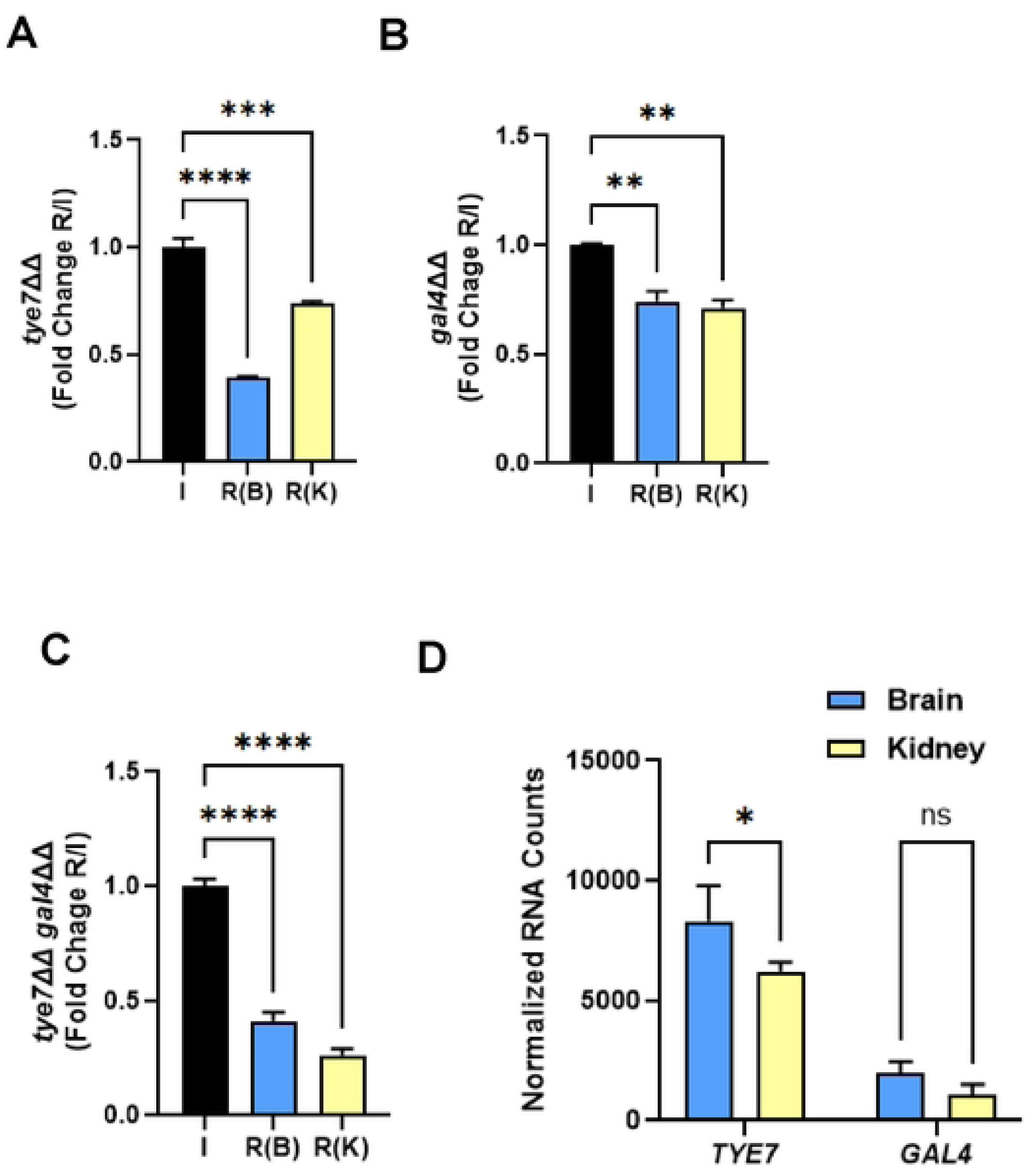
Tye7 is the dominant regulator of glycolytic gene expression during brain infection but is redundant with Gal4 in the kidney. A 1:1 mixture of the indicated mutants and WT were used to inoculate *il1r*^-/-^ mice (n = 3). The distribution of the strains in inoculum (I) and that recovered from brain R(B) and kidney R(K) was determined using barcodes as described in materials and methods. The fold change of recovered to inoculum (R/I) is indicated by bars with standard deviation indicated by error bars. A. WT:*tye7*ΔΔ mutant B. WT:*gal4*ΔΔ mutant. C. WT: *tye7*ΔΔ *gal4*ΔΔ mutant D. For A-D, statistical significance was determined by Student’s t test: ** p <0.01; *** p <0.001; **** p <0.0001. The expression of *TYE7* and *GAL4* in kidney and brain tissue is from data reported in reference 9. * p = 0.019, adjusted p value, Benjamin-Hochberg.

We previously reported the expression profile of *C. albicans* during infection of the brain and kidney using Nanostring nCounter® technology and a probe set of environmentally responsive genes which included both *TYE7* and *GAL4* (9). As shown in Fig. 2D, the expression of *TYE7* is 1.7-fold higher than *GAL4* in the brain but is not statistically different than *GAL4* in the kidney, suggesting that increased expression of *TYE7* may contribute to its increased importance during brain infection. Together, these data suggest that Tye7 is the primary regulator of carbon metabolism gene expression in the brain while either Tye7 or Gal4 is sufficient in the kidney.

### Bcr1 mediates initial brain infection in a process that is dependent on Ahr1 and independent of *ALS1/3*

Bcr1 is best characterized as a TF required for biofilm formation in a variety of contexts including models of intravenous catheter infection and oral denture infection (20, 21, 22). Bcr1 also governs oropharyngeal candidiasis which is an infection that shows characteristics of biofilm formation on mucosal tissue. Our competition data indicates that Bcr1 also plays a role in brain but a less important role in kidney infection (Fig. 3A); while the *bcr1*ΔΔ mutant shows reduced fitness in the kidney, the difference was less than two-fold. Bcr1 regulates the expression of cell wall and adhesin genes such as *ALS1* and *ALS3* which are involved in interaction with host cells (21, 22). Therefore, we hypothesized that Bcr1 may play a role in the initial infection of the brain.

**Figure 3.**
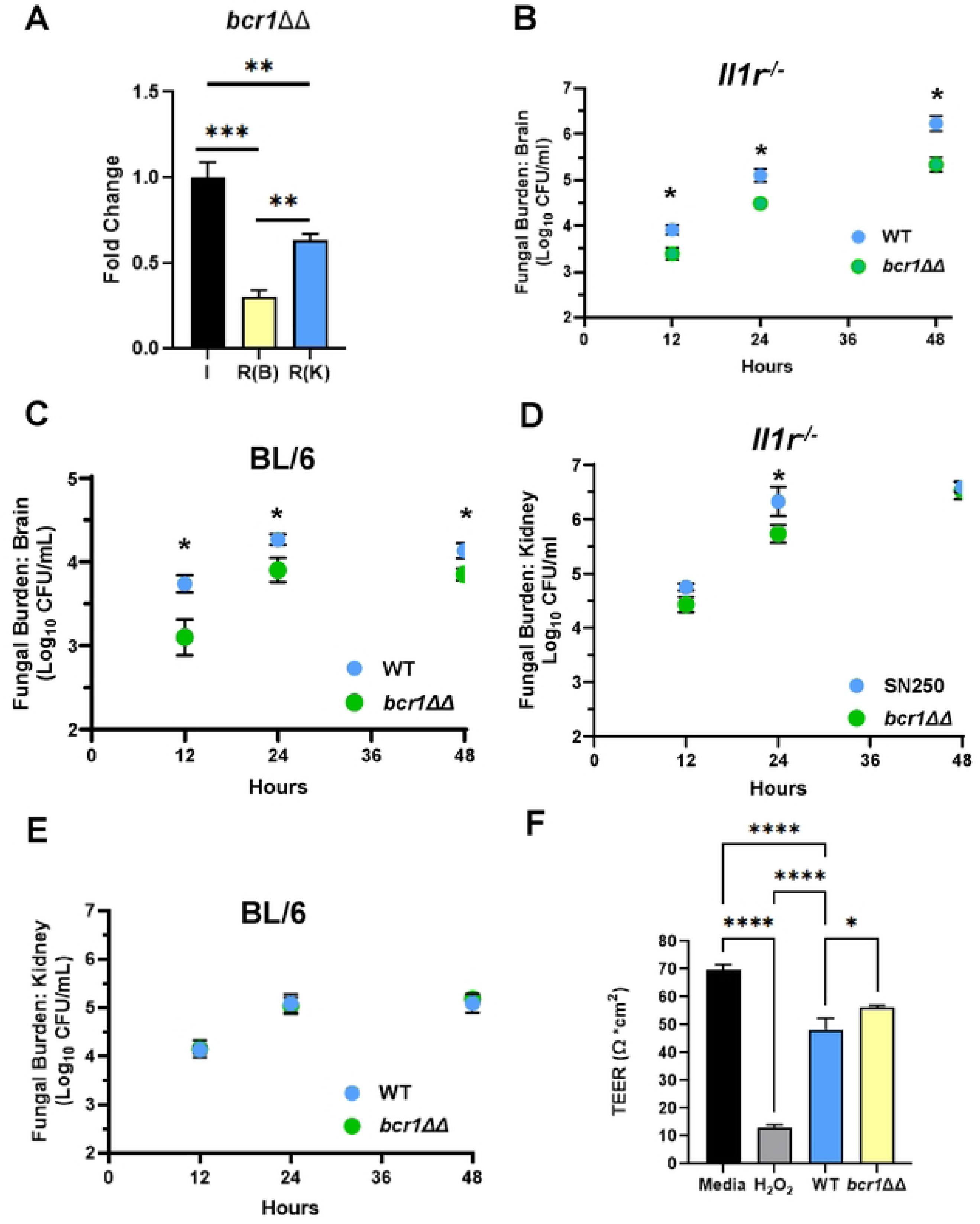
Bcr1 is required to establish infection in the brain but not the kidney during disseminated candidiasis. A. Competitive fitness of the *bcr1*ΔΔ mutant relative to WT during infection of *il1r*^-/-^ mice (n = 3). Statistical significance was determined by Student’s t test: ** p <0.01; *** p <0.001. Brain fungal burden of single strain infections of *il1r*^-/-^ (B) and BL/6 (C) mice with WT and *bcr1*ΔΔ mutant with 3 mice per strain per time point harvested. * p <0.05 by Student’s t test. Kidney fungal burden of single strain infections of *il1r*^-/-^ (D) and BL/6 (E) mice with WT and *bcr1*ΔΔ mutant with 3 mice per strain per time point harvested. * p <0.05 by Student’s t test. E. The transendothelial resistance (TEER) was determined using HbMEC/d3 cell monolayers as described in materials and methods. The monolayers were exposed to the indicated *C. albicans* strains for 12hr. The bars are means of two independent experiments performed in technical duplicate. Differences between groups were analyzed by One-way ANOVA with Dunnett’s correction for multiple comparison: * p <0.05; **** p <0.0001.

To test this hypothesis, we performed a time course experiment comparing WT and the *bcr1*ΔΔ mutant in single strain infections of the *il1r*^-/-^ mice at 12hr, 24hr and 48hr. Consistent with our hypothesis, the brain fungal burden infected of mice infected with the *bcr1*ΔΔ mutant was reduced by 0.5 log_10_ at 12hr (Fig. 3B); the difference between the WT and *bcr1*ΔΔ mutant strains remained similar at 24hr but increased to nearly 1 log_10_ at 48hr. Next, we performed the same time course experiment with immunocompetent BL/6 mice. The initial fungal burden was also reduced by ∼0.5 log_10_ in BL/6 mice infected with the *bcr1*ΔΔ mutant relative to WT (Fig. 3C). In contrast to *il1r*^-/-^ mice, the difference in brain fungal burden between mice infected with WT and *bcr1*ΔΔ mutant strains reduced over the time course (Fig. 3C), suggesting that the *bcr1*ΔΔ mutant may not be cleared as efficiently as WT.

We also examined the kidney fungal burden in the *il1r*^-/-^ mice and BL/6 time courses (Fig. 3D&E). There was no difference between mice infected with WT and the *bcr1*ΔΔ mutant at 12 and 48h; however, there was a statistically significant but modest difference at the 24hr time point (Fig. 3D). There was no difference in kidney fungal burden in BL/6 mice infected with WT or the *bcr1*ΔΔ mutant at any of the time points (Fig. 3E). These data suggest that Bcr1 contributes to the ability of *C. albicans* to establish infection in the brain while it does not make a significant contribution to kidney infection.

Next, we characterized the effect of the *bcr1*ΔΔ mutant on interactions with brain endothelial cells. Using an in vitro assay, Wu et al. showed that damage to, or disruption of, the brain endothelium by *C. albicans* correlates with brain burden in vivo (11). We, therefore, exposed monolayers of the <u>h</u>uman <u>b</u>rain <u>m</u>icrovascular <u>e</u>ndothelial <u>c</u>ell line, HbMEC/d3, to WT and *bcr1*ΔΔ mutant strains for 6hr and measured the membrane resistance compared to media alone (Fig. 3F) The *bcr1*ΔΔ mutant caused a modest, but significant, reduction in monolayer resistance relative to that caused by WT. This observation is consistent with the conclusion that Bcr1 plays a role in the interaction of *C. albicans* with brain endothelial cells during the establishment of infection in the brain.

### Bcr1 and Ahr1 function in a linear pathway to govern initial infection of the brain

To characterize the effect of Bcr1 on gene expression during brain infection, we used a Nanostring probe-set of 186 environmentally responsive genes among which are 57 hyphae-associated genes (9). In the case of the *bcr1*ΔΔ mutant, we were able to reproducibly isolate high quality RNA from brain tissue and compare the expression profile to brain tissue infected with the WT strain (Fig. 4A, Table S2). We also examined the effect of the *bcr1*ΔΔ mutant on *C. albicans* gene expression in the kidney (Fig. S3, Table S2). As shown in Fig. 4B, Bcr1 regulates the expression of a common set of genes in both organs but there are also distinctions in the profile. Consistent with previous in vitro and in vivo expression profiling of the *bcr1*ΔΔ mutant (23), the expression of the adhesins/invasins *ALS1* and *ALS3* was reduced in both brain and kidney (Fig. 4C&D); however, both genes are still expressed in the two organs.

**Figure 4.**
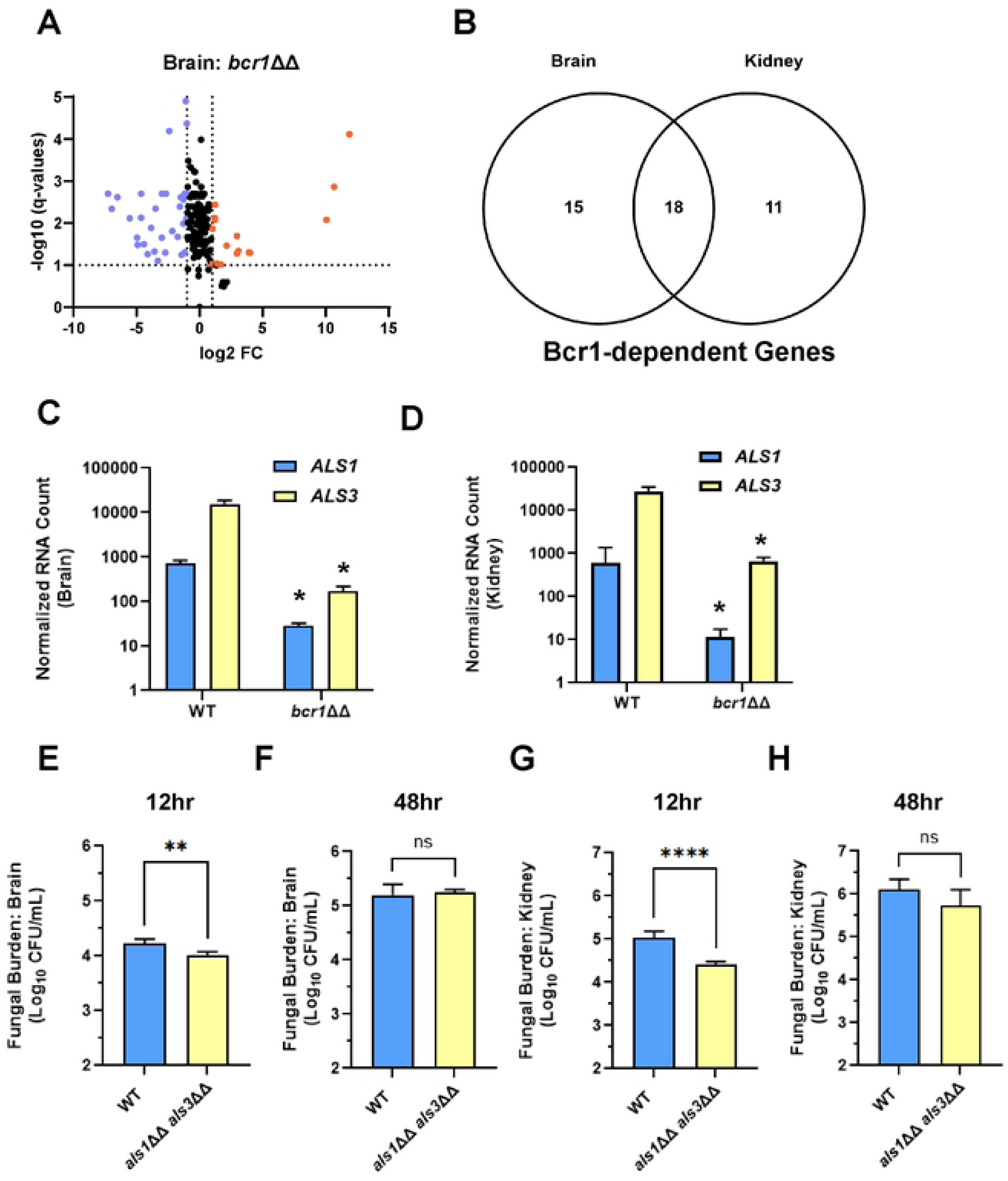
The Bcr1 targets *ALS1/3* play a minor role in establishing brain infection. A. Volcano plot of the transcription profile of the *bcr1*ΔΔ mutant in brain tissue using Nanostring nCounter technology and a probe-set of 155 environmentally responsive genes. Brain tissue was harvested 48hr post-infection with WT and the *bcr1*ΔΔ mutant (n=3 mice per strain). Purple genes are down regulated and red are up-regulated (log2 FC ± 1; FDR <0.1 using Benjamin Hochberg). B. Venn diagram comparing the sets of genes downregulated in the *bcr1*ΔΔ mutant relative to WT in the brain and kidney. C&D. Expression of *ALS1* and *ALS3* in WT and *bcr1*ΔΔ mutant in brain and kidney. * FDR <0.5. Brain (E&F) and kidney (G&H) fungal burden from single strain infections of BL/6 mice with WT and the *als1*ΔΔ *als3*ΔΔ double mutant harvested at 12hr and 48hr post-infection (n=3 per time point per strain). Student’s t test: ** p<0.01; **** p<0.0001.

Because Bcr1 affects the expression of both *ALS1* and *ALS3*, we compared the brain fungal burden of mice infected with an *als1*ΔΔ *als3*ΔΔ mutant to those infected with WT 12hr post-infection. The brain fungal burden of mice infected with the *als1*ΔΔ *als3*ΔΔ mutant was reduced compared to WT by 0.2 log10 CFU/ml (Fig. 4E). This is close to the limit of detection for our assay but suggests that lower levels of *ALS1* and *ALS3* expression may contribute to the reduced 12hr fungal brain burden observed for the *bcr1*ΔΔ mutant. However, it also indicates that other genes are likely to contribute. By 48hr, there is no difference in brain fungal burden between mice infected with the WT or the *als1*ΔΔ *als3*ΔΔ mutant (Fig. 4F), indicating that any effect of the double mutant is at the initial stage of infection. Strikingly, the kidney fungal burden of mice infected with the *als1*ΔΔ *als3*ΔΔ mutant is reduced 0.6 log10 compared to WT at 12hr post-infection (Fig. 4G). Because the *bcr1*ΔΔ mutant is able to infect the kidney to the same extent as WT, this observation indicates that the expression of *ALS1* and *ALS3* in the *bcr1*ΔΔ mutant is sufficient to support initial infection in the kidney. As in the brain, there is no difference in kidney fungal burden between mice infected with the WT or the *als1*ΔΔ *als3*ΔΔ mutant (Fig. 4H). The role for Als1 and Als3 in initial infection is consistent with their roles as adhesins.

Previously, we reported that the TF Ahr1 also affects the ability of *C. albicans* to initially establish infection of the brain (9). In infected brain and kidney tissue, the expression of *AHR1* is reduced in the *bcr1*ΔΔ mutant (Fig. 5A&B). If Bcr1 regulates the expression of *AHR1*, then we predicted that deletion of *AHR1* in the *bcr1*ΔΔ mutant background would result in a positive genetic interaction (24). The mice infected with the *ahr1*ΔΔ *bcr1*ΔΔ mutant have reduced brain fungal burden 12hr post-infection (Fig. 5C). Based on the multiplicative model of genetic interaction analysis (24), the *ahr1*ΔΔ *bcr1*ΔΔ mutant is predicted to have a 1.1 log_10_ reduction in brain burden relative to WT if Ahr1 and Bcr1 function independently. The change in brain fungal burden for the double mutant strain of 0.75 log_10_; the horizontal line shown in Fig. 5C indicates the predicted fungal burden of the double mutant if the TFs function independently. Therefore, the positive genetic interaction represented by these data supports the conclusion that Bcr1 functions upstream of Ahr1 to govern initial establishment of brain infection.

**Figure 5.**
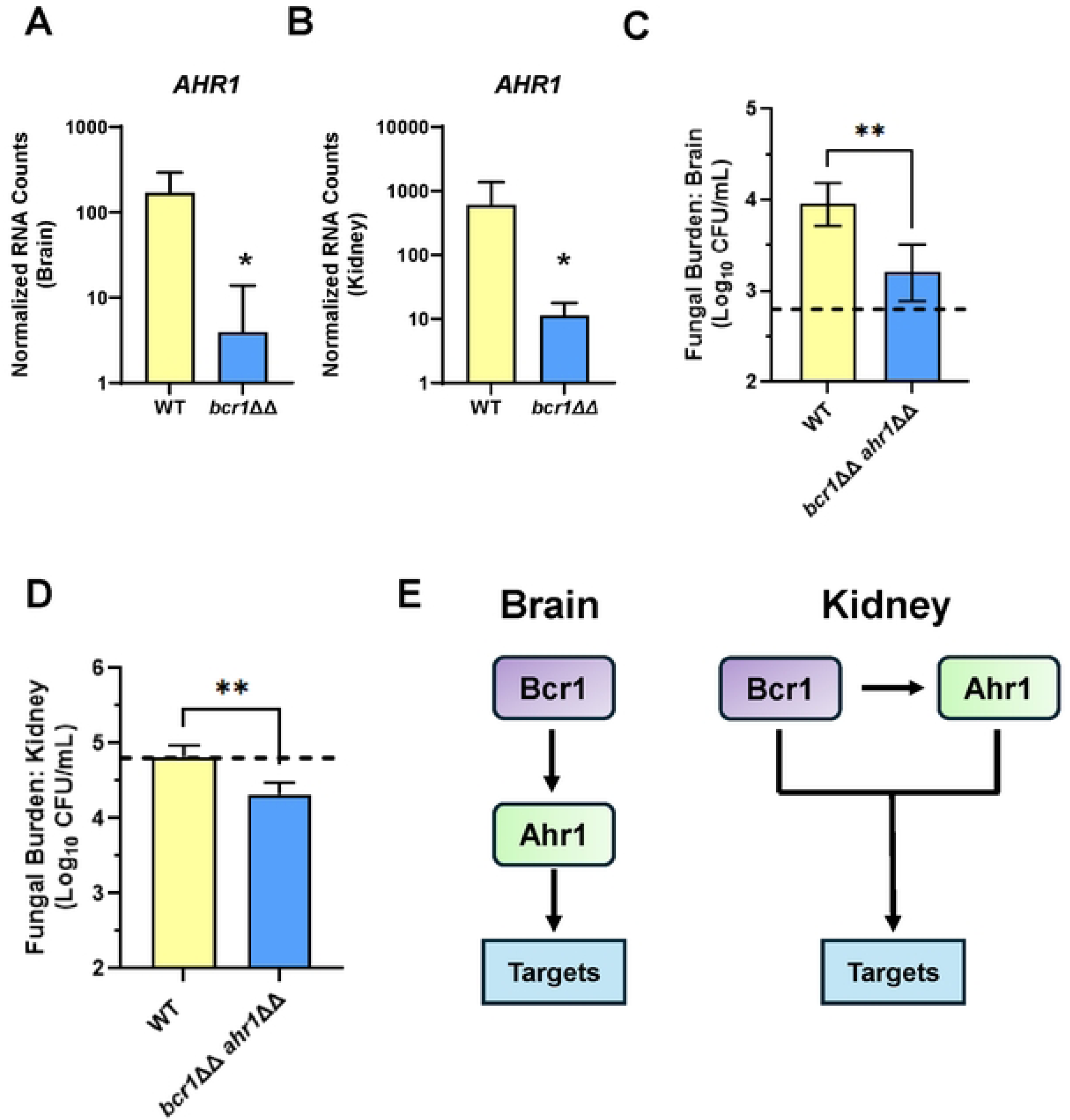
Bcr1 governs *AHR1* expression during brain and kidney infection via distinct regulatory circuits. A&B. Expression of *AHR1* in WT and *bcr1*ΔΔ mutant in brain and kidney tissue. * FDR <0.5. C. Fungal brain burden 12hr post-infection for BL/6 mice (n=5/strain) infected with WT or *bcr1*ΔΔ *ahr1*ΔΔ mutant. The dotted line indicates fungal burden predicted for the double mutant if the two genes function independently. Student’s t test ** p=0.0025. D. Fungal kidney burden 12hr post-infection for BL/6 mice (n=5/strain) infected with WT or *bcr1*ΔΔ *ahr1*ΔΔ mutant. The dotted line indicates fungal burden predicted for the double mutant if the two genes function independently. Student’s t test ** p=0.001. E. Regulatory circuits for brain and kidney based on the genetic interactions of *AHR1* and *BCR1* from data in C&D.

In contrast, the kidney fungal burden of mice infected with the *ahr1*ΔΔ *bcr1*ΔΔ mutant is 0.5 log10 less than that predicted based on the fungal burden of the two single mutants (Fig. 5D; the kidney fungal burden for the single mutants were not statistically different from WT (Fig. 3E). Therefore, Bcr1 and Ahr1 function cooperatively to govern initial infection of the kidney. Thus, the functional TF circuit for Bcr1 and Ahr1 depends on the specific organ that is infected (Fig. 5E) with a linear pathway operative in the brain while a more complex, cooperative circuit best explains the genetic interaction data for kidney infection.

### The regulators of hyphae morphogenesis, Efg1 and Flo8, have distinct effects on kidney and brain infection during disseminated candidiasis

The yeast-to-hyphal transition is one of the most intensively studied *C. albicans* virulence traits (24). Therefore, we wondered if transcriptional regulators of this hyphal morphogenesis would have similar effects in the brain and kidney. Efg1 is frequently referred to as the master regulator of hyphae morphogenesis and is required for virulence in the disseminated candidiasis model (25). Consistent with those phenotypes, the *efg1*ΔΔ mutant showed reduced fitness in both the brain and kidney (Table S1). Ume6 and Flo8 are two other central transcriptional regulators of hyphae formation that do so under a wide variety of in vitro induction conditions (26, 27). The transcriptional targets of Flo8 and Efg1 appear to overlap and there is evidence that Flo8 and Efg1 physically interact (27). However, Flo8 has not been studied to the same extent as Efg1, particularly with respect to in vivo phenotypes. Ume6 plays an important role in hyphal extension and functions through interactions with multiple other TFs (28). However, neither the *flo8*ΔΔ nor the *ume6*ΔΔ mutants are in the Homann collection (13).

Therefore, we constructed bar-coded *flo8*ΔΔ and *ume6*ΔΔ mutants and determined their competitive fitness relative to WT in *il1r*^-/-^ mice; we also confirmed the phenotype of the *efg1*ΔΔ mutant. Consistent with its phenotype in the primary screen, the *efg1*ΔΔ mutant was less fit in both the brain and kidney relative to WT (Fig. 6A). The *flo8*ΔΔ mutant was also less fit in both the kidney and brain (Fig. 6B). In contrast, the fitness of the *ume6*ΔΔ mutant was slightly reduced in the brain and was not statistically different from WT in the kidney (Fig. 6C). These data are consistent with previous qualitative/histological analysis of mice kidneys infected with the *ume6*ΔΔ mutant experiments showing robust infection of the organ (29), despite the prolonged survival of those mice compared to those infected with WT *C. albicans*.

**Figure 6.**
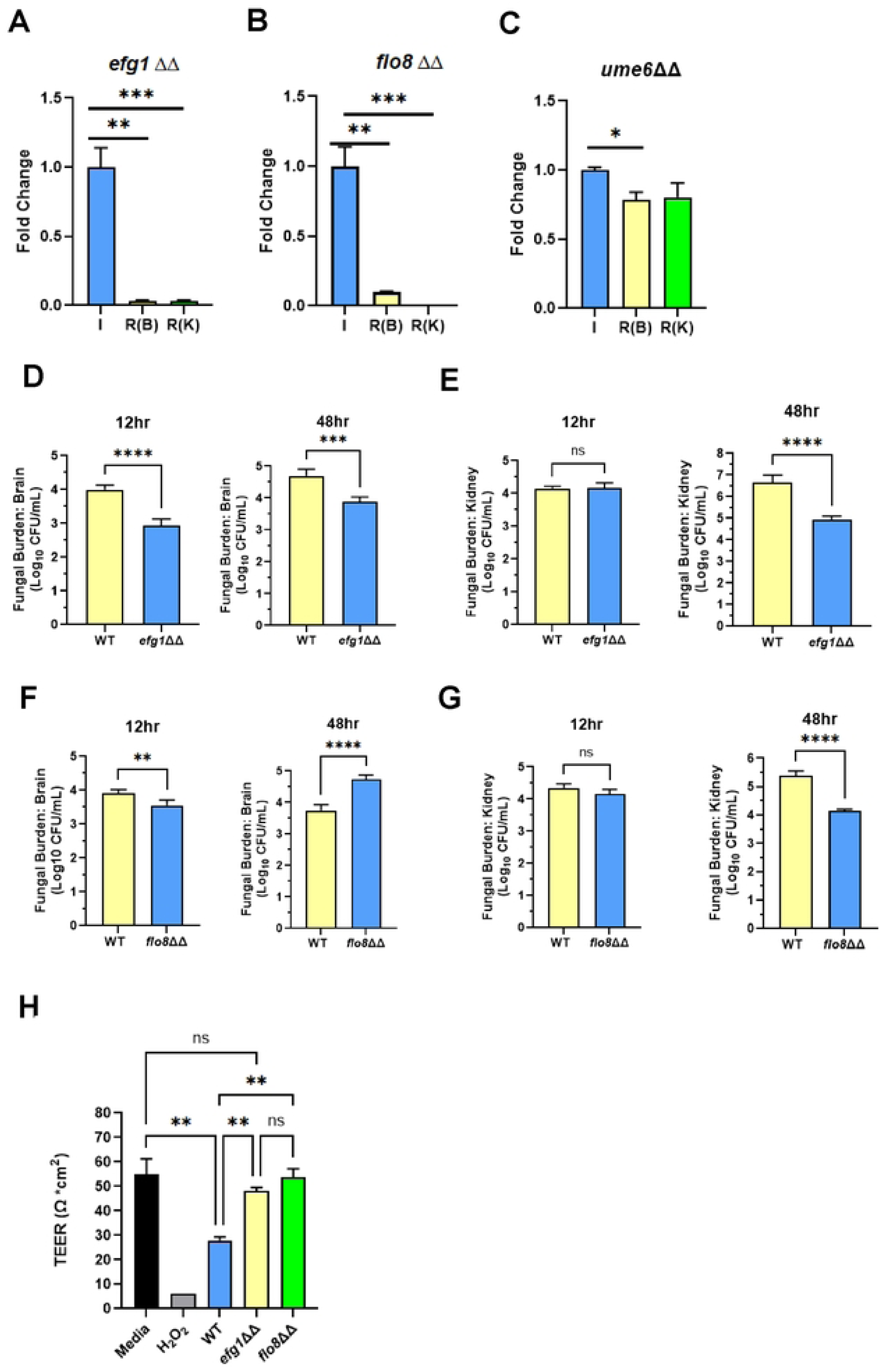
Efg1 and Flo8 play distinct roles in brain infection during disseminated candidiasis. A. A 1:1 mixture of the indicated mutants and WT were used to inoculate *il1r*^-/-^ mice (n = 3). The distribution of the strains in inoculum (I) and that recovered from brain R(B) and kidney R(K) was determined using barcodes as described in materials and methods. The fold change of recovered to inoculum (R/I) is indicated by bars with standard deviation indicated by error bars. Statistical significance determined by Student’s t test. A. WT:*efg1*ΔΔ mutant; ** p <0.001; *** p<0.0001. B. WT:*flo8*ΔΔ mutant; ** p <0.001; *** p<0.0001. C. WT:*ume6*ΔΔ mutant; * p<0.05. Brain (D) and kidney (E) fungal burden from single strain infections of BL/6 mice with WT and the *efg1*ΔΔ double mutant harvested at 12hr and 48hr post-infection (n=3 per time point per strain). Student’s t test: *** p<0.001; **** p<0.0001. Brain (D) and kidney (E) fungal burden from single strain infections of BL/6 mice with WT and the *flo8*ΔΔ double mutant harvested at 12hr and 48hr post-infection (n=3 per time point per strain). Student’s t test: ** p<0.01; **** p<0.0001. H. The transendothelial resistance (TEER) was determined using HbMEC/d3 cell monolayers as described in materials and methods. The monolayers were exposed to the indicated *C. albicans* strains for 12hr. The bars are means of two independent experiments performed in technical duplicate. Differences between groups were analyzed by One-way ANOVA with Dunnett’s correction for multiple comparisons: ** p <0.01.

We further characterized the role of Efg1 and Flo8 during brain and kidney infection in the BL/6 mouse background. The brain fungal burden was reduced by 1.1 log_10_ CFU/mL in mice infected with the *efg1*ΔΔ mutant relative to those infected with the WT strain after 12hr post-infection (Fig. 6D). After 48hr, the brain fungal burden in mice infected with the *efg1*ΔΔ mutant mice remained lower than WT (Fig. 6D). In contrast, the kidney fungal burden of mice infected with the *efg1*ΔΔ mutant was similar to those infected with WT at the 12hr time point (Fig. 6B) but was reduced >1 log_10_ CFU/mL 48hr post-infection. Thus, mutants lacking Efg1 have a reduced ability to establish infection in the brain but appear to be similar to WT with respect to their ability to establish infection of the kidney.

The *flo8*ΔΔ mutant did not have as severe a defect in initial brain infection (12hr) compared to the *efg1*ΔΔ mutant (-0.3 log_10_ CFU/mL, Fig. 6C versus Fig. 6E). Interestingly, the brain fungal burden of mice infected with the *flo8*ΔΔ mutant was higher than those infected with the WT strain 48hr after infection (Fig. 6F, 1 log_10_ CFU/mL). In the kidney, the *flo8*ΔΔ mutant was similar to the *efg1*ΔΔ mutant in that neither mutant affected fungal burden at 12hr while mice infected with either mutant had reduced kidney fungal burden 48hr after infection (Fig. 6G).

To determine if the differences in 12hr brain fungal burden between the *flo8*ΔΔ and *efg1*ΔΔ mutant were reflected in the ability of the mutants to damage brain endothelial cells, we exposed hCMEC/d3 cells to the *efg1*ΔΔ and *flo8*ΔΔ mutant as described above for the *bcr1*ΔΔ mutant (Fig. 3H). The resistance of the hCMEC/d3 cell layer exposed to either *flo8*ΔΔ or *efg1*ΔΔ mutant was not statistically different than that observed for cells exposed to media alone (Fig. 6H) while WT caused a profound reduction in resistance. Thus, the differences between the 12hr fungal burden observed for the *flo8*ΔΔ and *efg1*ΔΔ mutants do not correlate with their ability to disrupt endothelial cell integrity, suggesting mechanisms other than endothelial damage may contribute to their effect on initial infection of the brain.

### Flo8 and Efg1 govern the expression of overlapping and distinct sets of genes

Based on prior reports (27, 30), Flo8 and Efg1 have very similar functions during in vitro filamentation and in standard mouse models of infection and GI colonization. Indeed, our data for kidney infection supports the similarity between Efg1 and Flo8 (Fig. 6E&G). During brain infection, however, *FLO8* and *EFG1* deletion mutants have significantly different phenotypes both at 12hr and 48h. In an attempt to understand the basis of these phenotypic distinctions, we first asked if there were differences in the ability of the *efg1*ΔΔ and *flo8*ΔΔ mutants to filament in vivo. Using a previously described approach (31, 32), the sub-epidermal tissue of mice ears was co-injected with a 1:1 mixture of the *flo8*ΔΔ mutant labeled with iRFP and the WT reference strain labeled with mNEON. After 24hr, the amount of yeast and filamentous *C. albicans* for each mutant was determined by confocal microscopy as previously described. Similar to the *efg1*ΔΔ mutant (31), the *flo8*ΔΔ mutant did not form filaments in vivo (Fig. 7A) or in vitro (Fig. S4). Thus, it is unlikely that differences in morphogenesis account for the phenotypic distinctions of the two mutants during brain infection.

**Figure 7.**
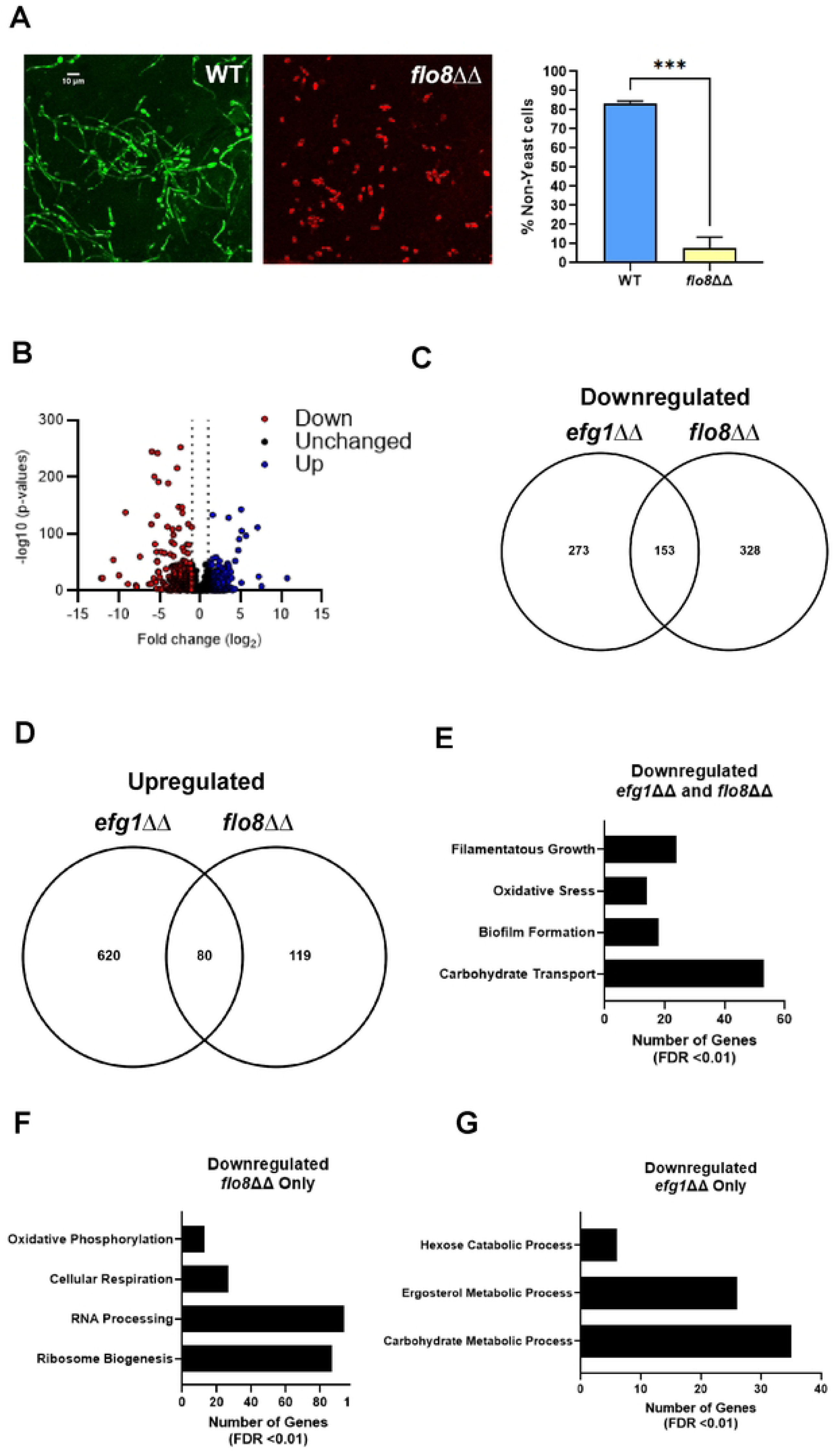
Efg1 and Flo8 have overlapping and distinct transcriptional regulons. A. Flo8 is required for *C. albicans* filamentation in vivo. A 1:1 mixture of WT (mNEON) and the *flo8*ΔΔ mutant (iRFP) was infected into the subepidermal layer of DB/A mouse ears. The ears were imaged 24hr later as described in materials and methods. A representative field showing WT and *flo8*ΔΔ mutant cells. Quantification of the distribution of filamentous and non-filamentous cells (mean and SEM from 4 infections) **** p<0.0001 Student’s t test. B. Volcano plot of transcriptional profile of the *flo8*ΔΔ mutant relative to WT after 4hr hyphal induction in RPMI medium supplemented with 10% bovine calf serum (n=3 biological replicates). Venn diagrams comparing the down-regulated (C) and (D) upregulated genes in the *flo8*ΔΔ and *efg1*ΔΔ mutants; data for *efg1*ΔΔ are from reference 46. GO terms enriched in sets of genes downregulated in both the *efg1*ΔΔ and *flo8*ΔΔ mutants (E); the *flo8*ΔΔ mutant only (F); and the *efg1*ΔΔ mutant only (G).

Next, we compared the transcriptional profiles of the *efg1*ΔΔ and *flo8*ΔΔ mutants in filament inducing, host-like media (RPMI+10% bovine calf serum, 37°C, 4hr); the low fungal burden of the *efg1*ΔΔ mutant prevented us from comparing the strains during brain infection using Nanostring. Previous transcriptional profiling experiments with the *flo8*ΔΔ mutant were based on microarray studies using rich medium containing serum and found that the Efg1 and Flo8 regulons overlapped (27). Cao et al. found that Flo8 was required for the expression of a subset of Efg1-regulated genes and could not identify any genes that were solely dependent on Flo8. Deletion of either *EFG1* or *FLO8* had a significant effect on transcription during hyphal induction (Fig. 7B) with the 1126 DEGs (426 down- and 700 up-regulated) in the case of the *efg1*ΔΔ mutant and 680 DEGs (481 down- and 199-up-regulated; log2 ±1; FDR <0.05; Table S3) for the *flo8*ΔΔ mutant. As shown in Fig. 7C&D, the regulons of Flo8 and Efg1 overlap but the number of genes that are uniquely regulated by each TF is larger than those that they share.

Consistent with prior reports (25, 27), GO term analysis of the set of genes downregulated in both mutants included filamentous growth and biofilm related genes (Fig. 7E). The large set of genes uniquely downregulated in the *flo8*ΔΔ mutant was enriched for genes involved in ribosome biogenesis and RNA processing (Fig. 7F). Genes involved in cellular respiration and oxidative phosphorylation were also downregulated, indicating that Flo8 plays a role in the regulation of carbon metabolism. In contrast, carbohydrate metabolism and hexose catabolism genes were downregulated in the *efg1*ΔΔ mutant (Fig. 7G). Interestingly, ergosterol biosynthesis genes were uniquely down regulated in the *efg1*ΔΔ mutant. These results clearly indicate the Flo8 does not only regulate the expression of a subset of genes governed by Efg1.

### The Efg1 and Flo8 regulons provide mechanistic insights into their distinct effects on brain infection

Next, we asked if differences in the expression profiles of the *efg1*ΔΔ and *flo8*ΔΔ mutants could provide insights into their phenotypes during brain infection. The expression of HSGs is similar between the two mutants (Fig. 8A) which is consistent with the reduced hyphae-formation both in vitro and in vivo (27, 28, 31). Importantly, *ECE1* expression is strongly reduced in each mutant. As discussed in the introduction, deletion of *ece1*ΔΔ leads to higher brain fungal burden in BL/6 mice due to reduced activation of the CARD9-NLRP3-IL1 pathway (8,9). Therefore, the *flo8*ΔΔ mutant phenocopies the *ece1*ΔΔ mutant but, despite similarly reduced *ECE1* expression, the *efg1*ΔΔ mutant does not. To further investigate this discrepancy, we used a flow-cytometry based assay to compare the number of neutrophils recruited to mouse brain tissue infected with WT, the *efg1*ΔΔ mutant or the *flo8*ΔΔ mutant (see ref. 9 for gating strategy). Consistent with the reduced *ECE1* expression in both mutants, the neutrophil content of brain tissue infected with either the *efg1*ΔΔ or the *flo8*ΔΔ mutant was significantly reduced relative to WT (Fig. 8B). As such, the difference in brain fungal burden between the two mutants must be related to factors other than neutrophil recruitment.

**Figure 8.**
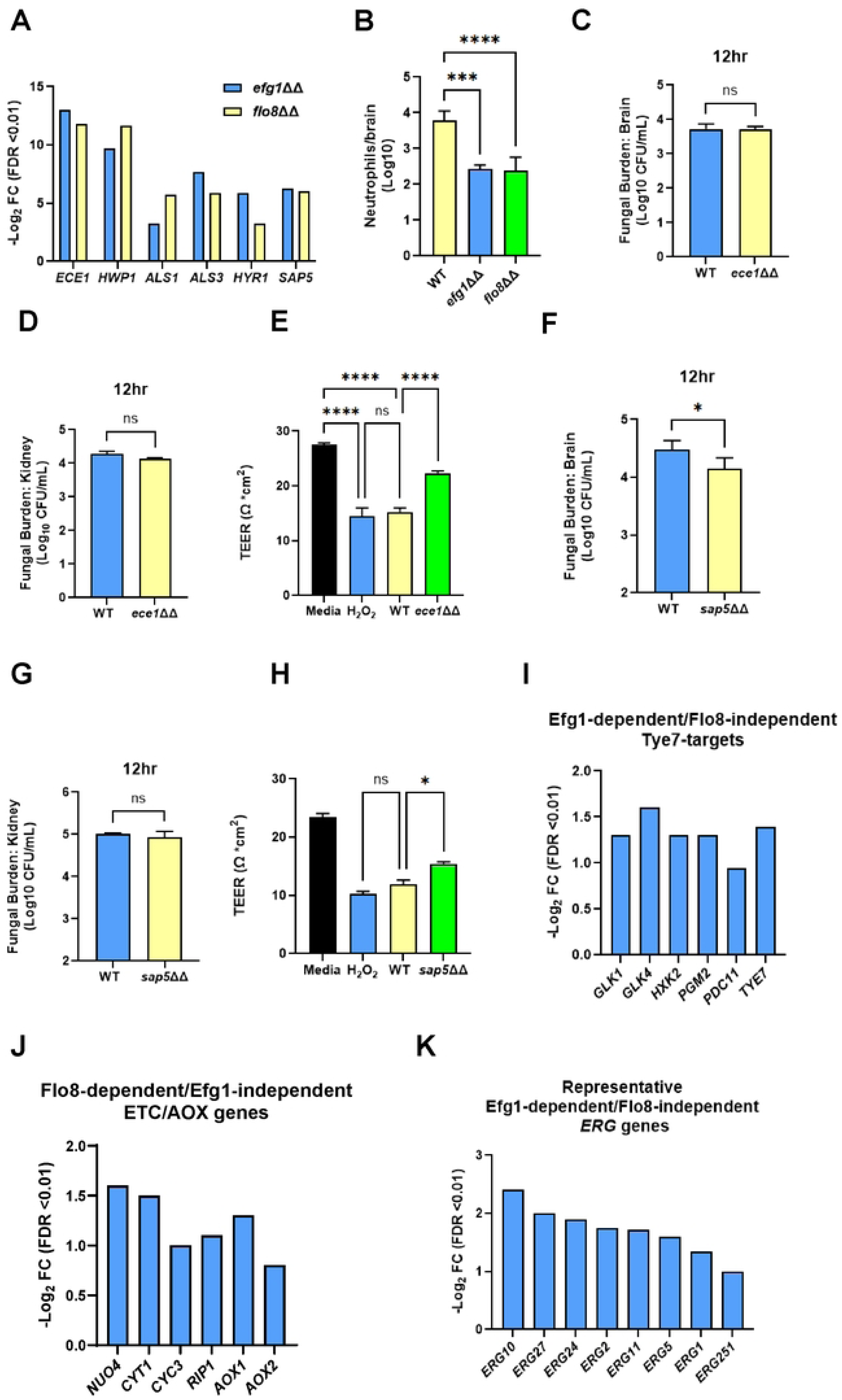
The Efg1 and Flo8 regulons provide insight into their distinct functions during brain infection. A. Comparison of the effect of Efg1 and Flo8 on the expression of selected hypha-specific genes. Note the data are expressed as the -Log2 and thus indicate reduced expression for all genes. B. The number of neutrophils recruited to the brain tissue of BL/6 mice at 24hr post infection with the indicated strains. The bars indicate mean and SEM of data pooled from two independent experiments with two mice per experiment. Differences between groups were determined by One-way ANOVA and Tukey’s correction for multiple comparisons: *** p=0.0001; **** p<0.0001. Brain (C) and kidney (D) fungal burden 12hr post infection of BL/6 mice with WT and the *ece1*ΔΔ mutant (n=5 mice/strain). NS p>0.05 by Student’s t test. E&H. The transendothelial resistance (TEER) was determined using HbMEC/d3 cell monolayers as described in materials and methods. The monolayers were exposed to the indicated *C. albicans* strains for 12hr. The bars are means of two independent experiments performed in technical duplicate. Differences between groups were analyzed by One-way ANOVA with Dunnett’s correction for multiple comparisons: **** p <0.0001. Brain (F) and kidney (G) fungal burden 12hr post infection of BL/6 mice with WT and the *sap5*ΔΔ mutant (n=5 mice/strain). * p<0.05; NS p>0.05 by Student’s t test. I-J. Expression of the functionally related in genes in the indicated mutants.

Candidalysin causes damage to both epithelial cells and endothelial cells and, therefore, could contribute to initial invasion into the brain (33, 34, 35). Both *efg1*ΔΔ and *flo8*ΔΔ mutants have reduced initial fungal burden, albeit to different extent, and we wondered if reduced *ECE1* expression in the two mutants contributed to this shared phenotype. However, the fungal burden of mice infected with the *ece1*ΔΔ mutant was not statistically different from WT in the brain (Fig. 8C) or the kidney (Fig. 8D). Thus, reduced expression of *ECE1* does not contribute to the reduced ability of the *efg1*ΔΔ and *flo8*ΔΔ mutants to establish initial brain infection. Ece1 also does not play a role in the initial infection of the kidney despite its reduced ability the *ece1*ΔΔ mutant to damage endothelial cells (33). Consistent with that finding, the *ece1*ΔΔ mutant reduces the resistance of hMBEC cell monolayers much less than does WT (Fig. 8E). Thus, despite reduced damage to endothelial cells, the *ece1*ΔΔ mutant is able to establish infection as well as WT in both the brain and kidney.

The secreted aspartyl proteases (SAPs) have been shown to be important for brain infection by our group and Wu et al (9, 11). We also found that *SAP5* is expressed at much higher levels in the brain than the other members of the SAP family (9). In addition, the *sap5*ΔΔ mutant has reduced brain fungal burden at 48hr (9). Both the *flo8*ΔΔ and *efg1*ΔΔ mutants express *SAP5* at much lower levels than WT (Fig. 8A). We, therefore, compared the 12hr brain and kidney burden of mice infected with WT and *sap5*ΔΔ mutant strains (Fig. 8F&G). The brains infected with the *sap5*ΔΔ mutant have reduced fungal burden relative to WT at 12hr but the kidneys do not. Indeed, the reduction in fungal burden observed for the *sap5*ΔΔ mutant (-0.3 log10) is similar to that observed for the *flo8*ΔΔ mutant (-0.3 log10, Fig. 6F). Exposure of BEC monolayers to purified Sap2 has been shown to reduce their resistance (11). Consistent with this finding, exposure of hCMEC/d3 cell monolayers to the *sap5*ΔΔ mutant causes less reduction in monolayer resistance compared to WT (Fig. 8H). These data, therefore, are consistent with the conclusion that a portion of the modest reduction in 12hr fungal brain burden observed in mice infected with the *flo8*ΔΔ mutant is due to reduced *SAP5* expression. While *SAP5* expression is reduced in the *efg1*ΔΔ mutant, other genes governed by Efg1 must also be required to establish initial infection in the brain.

Because the brains of mice infected with either the *efg1*ΔΔ and *flo8*ΔΔ mutant have reduced neutrophil recruitment (Fig. 6H), the differences in fungal burden between the two mutants seem most likely because *efg1*ΔΔ mutant does not replicate as well as the *flo8*ΔΔ mutant in the brain environment. As a result, the flo8ΔΔ mutant is able to phenocopy the ece1ΔΔ mutant and achieve higher brain fungal burden than WT. To identify genes that may contribute to the reduced fitness of the *efg1*ΔΔ mutant, we examined the set of genes uniquely regulated by the two TFs.

Genes involved in hexose metabolism were enriched in the set of genes uniquely downregulated in the *efg1*ΔΔ mutant (Fig. 8I) compared to the *flo8*ΔΔ mutant. Multiple key glycolysis-related genes were within this set including the hexokinases *HXK2*, *GLK1* and *GLK4* which catalyze the production of glucose-6-phosphate from glucose, the first irreversible step of glycolysis. Similarly, *PGM2* is a phosphoglucomutase that converts glucose-1-phosphate to glucose-6-phosphate. Therefore, it appears that Efg1 regulates genes involved in the initial steps of glycolysis. Furthermore, Efg1 is required for the full expression of *TYE7*, which is downregulated ∼3-fold in the *efg1*ΔΔ mutant. Multiple glycolysis-related genes downregulated in the *efg1*ΔΔ mutant are Tye7-targets (17). Indeed, Efg1 ChIP-Seq experiments reported by Cravener et al. found that Tye7 is a direct target of Efg1 but that the glucokinases *GLK1/4* were indirect targets, further supporting our model (36).

In contrast to Efg1, Flo8 is required for the expression of genes involved in the respiration and, specifically, the electron-transfer complex (ETC) as well as the bypass respiratory pathway components alternative-oxidases (*AOX*) 1 and 2 (Fig. 8J). The ETC-associated are critical for *C. albicans* growth in the presence of non-glucose carbon sources while loss of *AOX* function in ETC mutants exacerbates their growth defects on non-glucose carbon sources (37). However, loss of *AOX2* function alone, for example, has no effect on fungal brain burden. In addition, the expression of AOX2 is lower in the brain relative to the kidney (Table SX). Therefore, an important distinction between the Efg1 and Flo8 is that Efg1 appears to regulate carbon metabolism genes (glycolysis) that are important for brain infection while Flo8 regulates those (ETC/AOX) that are dispensable for replication in brain tissue.

A second set of genes that are critical for fitness during infection and that are Efg1-dependent/Flo8-independent are those in the ergosterol (*ERG*) biosynthesis pathway (Fig. 8K). Although Efg1 has been reported to regulate some *ERG* genes such as the key biofilm *ERG* gene *ERG251* (36, 38), our data indicates that in host-like/hyphal induction conditions Efg1 is an important regulator of ergosterol biosynthesis genes. Consistent with that conclusion, Xiong et al. recently reported that the *efg1*ΔΔ mutant is hypersusceptible to the ergosterol biosynthesis inhibitor fluconazole in RPMI medium (38). The ergosterol pathway is critical for the ability of *C. albicans* to cause mammalian infection. For example, Becker et al. who used a library of strains containing *pTET*-regulated *ERG* gene alleles to show that reduced expression of *ERG* genes correspondingly reduced virulence (39).

Taken together, these data suggest that the reduced expression of glycolysis- and ergosterol biosynthesis genes in the *efg1*ΔΔ mutant are likely to contribute to its inability to replicate in the brain whereas the genes regulated by Flo8 are not necessary for replication. As a result, infection of the brain by the *flo8*ΔΔ mutant fails to recruit neutrophils to clear the fungus and achieve higher fungal burden than the corresponding WT strain. The *efg1*ΔΔ mutant, on the other hand, is unable to replicate due, in part, to reduced glycolysis- and *ERG*-gene expression and, therefore, establishes a much lower level infection despite reduced recruitment of neutrophils.

## Discussion

*C. albicans* is a versatile fungal pathogen that can both colonize and cause disease in multiple anatomical niches of the human body (2). However, the majority of published data regarding the genetic mechanisms underlying disseminated *C. albicans* infections have focused on a single mammalian target organ: the kidney. Our systematic, functional genetics analysis of the transcription factor network that governs the ability of *C. albicans* to disseminate to the brain was designed to address the question of whether those same genetic mechanisms also apply to other target organs. In general, the answer to that question appears to be, yes: TF mutants that reduce *C. albicans* fitness in the brain also reduce fitness in the canonical target organ, the kidney.

It is important to keep in mind that our approach employs relative fungal burden as a measure of fitness. Changes in relative fitness during disseminated infection can arise through a variety of mechanisms related to initial dissemination and replication within the bloodstream, interaction with the target organ, transition from bloodstream to the target organ, and replication within the target organ. In other words, target organ fitness is composite of three variables: 1) infectivity, the ability to establish infection; 2) replication rate, the ability to growth in the target organ: and 3) clearance rate, susceptibility to host response. We were focused primarily on pathogen-centered determinants of fitness rather than host factors, which is one of the reasons that we used a mouse strain lacking a key arm of the initial innate immune response to *C. albicans* in our primary.

However, as our follow-up studies of Flo8 and Efg1 revealed, the host response can clearly be a key driver of apparent target organ fitness (Fig. 7&8). One of the first target organ distinctions that we observed is that the NLRP3-IL1 axis plays a much more important role in mediating initial clearance in the brain than it does in the kidney during infection with WT *C. albicans* (Fig. 1A&B). We observed this target organ distinction at D2 post-infection; in our hands, *il1r*^-/-^ mice did not consistently survive to D3 which is why we harvested animals at D2. Others have reported that the kidney fungal burden is also increased in the kidneys of *il1r*^-/-^ mice relative to WT at later time points whereas there is no difference at D1 post-infection (40), indicating there is a temporal component to these distinctions.

In addition to the TFs upon which we focused follow-up studies, Cup9 also illustrates the niche dependency of TF function during *C. albicans* infection. The Perez lab identified the *cup9*ΔΔ mutant in a screen for TFs that affected oropharyngeal candidiasis (OPC) and found that it showed increased competitive fitness in a mouse model of OPC (15). Alternatively, Cup9 is required for full fitness in a model of vaginal candidiasis. Our results indicate that the *cup9*ΔΔ mutant is less fit during brain infection but is as fit as WT in the kidney (Fig. S2A&S5A). In vitro and during oral infection, the *cup9*ΔΔ mutant shows increased filamentation and filament length (15), while in our ear model of filamentation we observed no difference in either proportion of filaments or filament length (31). These data demonstrate that the role of Cup9 during *C. albicans* infection depends upon the specific organ that is infected.

The role of Tye7 during infection is also highly context dependent. Either Tye7 or Gal4 are sufficient to maintain expression of carbon metabolism genes at levels necessary to support fitness in the kidney (17). In contrast, Perez et al. found that Tye7 is required for GI colonization whereas Gal4 is dispensable (19) which is the same as the pattern we observed for brain infection (Fig. 2). Tye7 expression, but not *GAL4*, is reduced in the *efg1*ΔΔ mutant along with multiple known Tye7 targets including hexokinases. In their studies of the neurotropic fungus *Cryptococcus neoformans*, the Perfect and Kronstad labs found that hexokinase mutants were able to replicate in the lung but not in the brain (41). Glucose is the primary carbon source in the brain whereas non-glucose carbon sources such as acetate and lactate are more abundant in other niches. Tye7 appears to play a more comprehensive role in the regulation of glycolytic genes based on studies from multiple (17, 18), a conclusion that is supported by its dominant effect on C. albicans fitness in the brain.

In order to infect the brain, *C. albicans* and other pathogens must cross the BBB which is a unique endothelial structure relative to the endothelium in other tissues (12). We characterized the effect of three TFs (Bcr1, Efg1, and Flo8) on the ability of *C. albicans* to establish brain and kidney infection at 12hr post-infection; earlier time points led to highly variable results. At a broad level, we reasoned this approach would provide insights into the whether the genetic requirements for initial infection of the two organs were similar; we also hypothesized that in vitro experiments with the hBMEC cells would allow us to identify mutants with altered interactions with the BBB.

Through this comparison of early brain and kidney infection, we identified distinctions in the genetic requirements for infection of the two organs. Bcr1, Efg1, Flo8, and Sap5 are required for WT brain fungal burden at 12hr but have no effect on kidney fungal burden. The adhesin/invasins *ALS1* and *ALS3*, on the other hand, have a small effect on early brain fungal burden and a more biologically significant effect in the kidney (Fig. 4C-H). *ALS1* and *ALS3* are well-studied adhesins/invasins that mediate interactions with epithelial and endothelial cells (42). In a mouse model of OPC, the oral fungal burden of mice infected with the double mutant is lower than WT. Single mutants of *ALS1* and *ALS3* have not been reported to affect *C. albicans* virulence and, to our knowledge, the double mutant has not been tested in the disseminated model of candidiasis. The reduced fungal burden at early time points we observed for the *als1*ΔΔ *als3*ΔΔ mutant matches its well-characterized roles in adhesion. The transient nature of the fitness defect for the *als1*ΔΔ *als3*ΔΔ mutant further supports this specific role during dissemination.

While previous studies have focused on the overlapping functions of Flo8 and Efg1 (27), the distinct phenotypes of the *efg1*ΔΔ and *flo8*ΔΔ mutants both during infection and with respect to their in vitro transcriptional profiles clearly establish them as TFs with both overlapping and independent functions. We propose that the modestly reduced initial brain fungal burden observed in mice infected with the *flo8*ΔΔ mutant is likely a composite phenotype due to the reduced expression of multiple genes that also make modest contributions to initial brain infection: *SAP5*, *ALS1*, *ALS3*, and *AHR1* (log2 fold change in *flo8*ΔΔ mutant = -3.2; see Table S1). Efg1 has a similar effect on the expression of *SAP5*, *ALS1*, and *ALS3* but the *efg1*ΔΔ mutant has a more severe brain fungal burden phenotype, suggesting it must govern other processes required for establishing brain infection. Importantly, neither Flo8 nor Efg1 is required for establishing infection in the kidney; because both Efg1 and Flo8 modulate *ALS1* and *ALS3* expression, this suggests that the expression of those two adhesin/invasins is sufficient to mediate initial infection of the kidney.

Finally, our results have implications with respect to the general mechanism by which *C. albicans* disseminates from the bloodstream to infect organs during dissemination. First, hyphal morphogenesis is not necessary for strains to disseminate to either the kidney or the brain. Neither the *flo8*ΔΔ nor the *efg1*ΔΔ mutant forms filaments in vitro or in vivo; yet the fungal burden established in either brain or the kidney is similar to, or within ∼ 1 log10, of that established by a WT strain. While this concept has been fairly well accepted from kidney-based studies, it had not been firmly established for the brain. Lionakis et al. concluded that hyphae formation was dispensable for brain infection based on their experiments with a deletion mutant of the cyclin *HGC1* (3, 8). Indeed, we also observed no difference in competitive fitness for the *hgc1*ΔΔ mutant in either brain or kidney (Fig. S5B). However, the *hgc1*ΔΔ mutant initiates hyphae formation and expresses hyphal associated genes such as *ECE1*, *HWP1*, *ALS3*, and *SAP5* (43, 44). While the *hgc1*ΔΔ mutant forms shorter hyphae in vitro, recent data indicate that the mutant forms relatively normal hyphae during oral infection and biofilm formation (44). Like the *hgc1*ΔΔ mutant, the *ume6*ΔΔ mutant forms shorter hyphae in vivo and in vitro (28, 31); as shown in Fig. 6A, its competitive fitness is similar to WT as well. Together, these data indicate that mutants with reduced hyphae formation or shorter filaments are able to disseminate to both the brain and kidney, supporting the notion that full hyphal filamentation is not necessary for *C. albicans* to exit the bloodstream and infect either organ.

Candidalysin (*ECE1*) is expressed in hyphae and causes damage to host cells including endothelial cells (45). If mutants with reduced hyphae formation and reduced *ECE1* expression can establish infection of the brain and kidney, then it would follow that candidalysin may be dispensable for this process. Swidergall et al. reported that the *ece1*ΔΔ mutant causes much less damage to endothelial cells compared to WT in an in vitro assay (33) and we showed that the mutant caused less damage to HbMEC/d3 cell monolayers (Fig. 8E). Despite these decreases in endothelial cell damage, the *ece1*ΔΔ mutant is able to establish initial infection in the brain and kidney to the same extent as a WT strain (Fig. 8C&D). Furthermore, Efg1 and Flo8 are required for endothelial cell damage in both brain and kidney yet they are able to establish significant brain and kidney infections. Overall, these data suggest that direct damage of endothelial cells, at least as measured using TEER assays, is not necessary for *C. albicans* to disseminate to either the brain or the kidney. Direct endothelial damage may play a role but other mechanisms such as endocytosis, transcytosis, and, perhaps, phagocyte-mediated Trojan Horse processes appear likely to make significant contributions to this process.

In summary, our large-scale analysis of the role of transcriptional regulators in disseminated *C. albicans* infection has shown that its ability to infect multiple organs is due, in part, to the fact that TFs play organ-distinct functions in the process of dissemination. We have also shown that neither filamentation nor direct damage of endothelial cells correlates with dissemination to either the brain or kidney. While our work has generated new insights into the process by which *C. albicans* infects deep organs, there remain a number of important questions regarding the detailed mechanisms of this central aspect of *C. albicans* pathobiology.

## Materials and methods

### Microbiological methods and Strains

The reference and transcription factor mutant strains were from the library generated by Homann et al. (13) in the SN background and were obtained from the Fungal Genetics Stock Center. All *C. albicans* strains were pre-cultured overnight in yeast peptone dextrose (YPD) medium at 30^0^ C and standard recipes were used to prepare the YPD plates/media (14). The *als1*ΔΔ *als3*ΔΔ mutant was generated in the SC5314 background and compared to its parental strain (34). Table S4 summarizes information on the strains used in this work.

### Mammalian cell culture methods

hCMEC/d3 cells, (Sigma-Aldrich, Cat# SCC066) were routinely grown in collagen coated T75 non-Treated cell culture flasks (Thermo, Cat# <u>156800</u>) in growth media: EBM-2 Basal Medium (Lonza, Cat# CC-3156) supplemented with 1 mL Bovine Brain Extract (Lonza, Cat# CC-4092) w/heparin, 250 µL hegf (Lonza, Cat# CC-4017C), 1.4 µM Hydrocortisone (Sigma, Cat# H0888), 1% Penicillin-Streptomycin, 5% FBS (Fetal Bovine Serum; Cat# A52094-01) per 250mL. Cells were incubated at 37°C in a humidified incubator with 5% CO_2_ and growth media was refreshed every two days. Cells were passaged using TrypleExpress (Gibco, Cat# 12604021) at ∼80% confluency and were not used beyond passage 30. Differentiation media: 1% FBS, 1% penicillin-streptomycin, 1.4µM Hydrocortisone, 5µg/mL ascorbic acid (Millipore Sigma Aldrich, Cat# A92902), 1% Chemically defined lipid concentrate (Gibco, Cat# 12563011), 10mM HEPES (Gibco, Cat# 15630106).

### Strain construction

Standard lithium acetate transformation methods were used to construct additional *C. albicans* mutant strains (50) from the SN152 parental strain using the transient CRISPR/Cas9 method. The oligonucleotide and plasmid used to construct the mutant strains in this study are listed in Table S5. Briefly, to generate the *ume6ΔΔ* mutant, one copy of *UME6* was deleted with a *HIS1* cassette which was amplified from the pFA-LHL plasmid using UME6.P1 and UME6.P2. The second allele of *UME6* was deleted with a *LEU2* cassette using the primer pair UME6.P3 and UME6.P4 which contains one of the barcodes (ST03) used previously by Homann et al (13) and was amplified from the pUC19-LEU2 plasmid. To generate the *bcr1ΔΔ ahr1ΔΔ* double mutant, both copies of *AHR1* were deleted in the *bcr1ΔΔ* mutant background using *ARG4* cassette generated from the pFA-LAL plasmid using primer pair AHR.P1 and AHR1.P2. To generate the *flo8ΔΔ* mutant, both copies of *FLO8* were deleted in the SN152 background strain using primer pair FLO8.P1 and FLO8.P2 which contains one of the barcodes (ST05) and was amplified from the pUC19-LEU2 plasmid. The correct transformants were further used to generate the prototrophic *flo8ΔΔ* mutant strain by integrating ENO1-iRFP-HIS1 followed by RP10 integration of pEX-pARG4.

### In vivo competitive fitness assay

Animal studies were approved by the University of Iowa IACUC (protocol number: 3082064/exp. 10/06/2029). For in vivo inoculation, 15 *C. albicans* TF mutants were grown overnight at 30^0^ C in YPD media, harvested and washed twice with sterile 1X PBS. Following washes with 1X PBS, individual strains were enumerated using a countess II automated cell counter. Adjusted cell concentrations ranged from approximately 6.4 x 10^8^ to 1.1 x 10^9^ cells/ml. To generate a pooled 10x inoculum, a final volume of 50ml containing 5 x 10^7^ cells/ml was prepared, corresponding to a total of 2.5 x 10^9^. This total was divided equally among 15 strains, such that volumes containing 1.67 x 10^8^ cells from each strain were combined in equal cell numbers to generate the pooled inoculum. 1X inoculum was prepared which we used for the tail vein injections and remaining 10X inoculum was used as an initial inoculum (I).

Female *il1r*^-/-^ mice (6-7 weeks old, BL6 background, breeding pairs obtained from Jackson Labs, 5 per pool) were injected intravenously with 5 x 10^5^ colony forming units (CFUs) in 100 µl PBS. The mice were monitored daily for clinical changes and those who demonstrated symptoms of severe disease (fur ruffling, abnormal posture, and/or failure to respond to surroundings) were euthanized immediately. At 48hr post-infection, mice were euthanized; kidney and brains were harvested and homogenized in 500 µl of PBS; and 100 µl of cells were plated on YPD plates. After incubation at 30^0^ C for 2 days, the resulting lawn of cells was scraped off the plates using a cell scraper (Biologix, Cat# 70-1180) and collected in 15 ml conical tubes. MasterPure Yeast DNA Purification kit (Biosearch technologies, cat# MPY80200) was used to prepare genomic DNA. Cell lysis and precipitation of the gDNA was carried out as per the manufacturers protocol except, the final DNA product was suspended in 200 µl of water.

The relative abundance of the individual mutants in each pool was determined using a quantitative PCR method (BioRad). Two primers (one specific to the signature tag and other “common” primer to the *C. dubliniensis HIS1)* were used to determine the abundance for each strain. The qPCR reaction (20 µL) contained 500 ng of gDNA, 10 µM of each primer and 1x iTaq Universal SYBR Green Supermix (Cat# 1725121, BioRad). The relative changes in gDNA amounts were calculated by the 2^-ΔΔCt^ method and actin was used as a measure of total fungal DNA. The competitive fitness score is the fold change in the abundance of each barcode/strain in the sample recovered from mouse organs (R(B) and R(K) relative to the abundance of each barcode/strain in the initial inoculum (I). Data reported are the average from 4 to 5 biological replicates carried out in technical triplicate.

### Mouse model of disseminated candidiasis using single strain infections

BL/6 female mice (5 per group, 6 – 8 weeks old; Jax) or IL1RKO mice were inoculated by lateral tail vein injection with 5 x 10^5^ CFUs of the indicated strains. Mice were monitored daily and those who demonstrated symptoms of severe disease (fur ruffling, abnormal posture, and/or failure to respond to the surroundings) were euthanized immediately. Organs (brain and kidney) were harvested at 12, 24 or 48 hr post-infection as described above. A serial dilution of lysates (10 µl of 10-fold dilution series) was spotted on YPD plates for quantitative fungal burden (colony forming units/mL) was determined. Statistical significance was determined on the log-transformed values using unpaired *t*-test on one-way ANOVA followed by correction for multiple comparisons when more than two groups were used.

### In vitro interaction of *Candida albicans* with brain endothelial cells

Transwell inserts (Corning, 8 µM pore polycarbonate, Cat# 3403) were coated with collagen, then 900µL of growth media was added to the basal well of each transwell. 1×10^5^/mL hCMEC/d3 cells were added to the apical side of the transwell in 350µL growth medium and plates were incubated at 37°C, 5% CO_2_ for 4 days with growth media replacement on day 2. After 4 days of cultivation, growth media was replaced with differentiation media and cells were incubated for an additional 24 hours. Overnight YPD cultures of *C. albicans* were enumerated and diluted 2.85×10^6^/mL in differentiation media. Media was removed from the apical transwells and replaced with 350µL of *C. albicans* cell suspension for 1×10^6^ cells per well. Transwells were co-incubated with *C. albicans* at 37°C with 5% CO_2_ for 12 hours, then equilibrated to RT for 1 hour on the benchtop. Transendothelial electrical resistance (TEER) measurements were recorded with an EVOM Manual voltmeter (WPI, Cat# EVM-MT-03-01). Each well was placed inside the ENDOHM 6G (WPI, Cat# EVM-EL-03-01-01) chamber containing 1mL of RT differentiation media and resistance (R; ohms) of each well was measured in technical duplicate. TEER values were then calculated using TEER= ((R_total_-R_blank_)*0.33cm^2^) and data analyzed using two-way ANOVA in Prism.

### RNA isolation from *C. albicans* infected organs

At 48hr post-infection, mice were euthanized following the protocol approved by the University of Iowa IACUC. Organs (brain and kidney) were harvested and collected into ice-cold RNA later solution. The brain/kidney was then transferred to a mortar and flash frozen with liquid nitrogen. Using a pestle, the frozen organ was ground to a fine powder. The resulting powder was collected in a 5 ml Eppendorf tube and 1 ml of ice-cold Trizol was added. The samples were placed on a rocker at RT for 15 min, transferred into 1.5 ml Eppendorf tube and centrifuged at 10K RCF at 4^0^ C for 10 min. The cleared Trizol was collected into 1.5 ml Eppendorf tube and 200 µl of RNase free chloroform was added to each sample. The tubes were shaken vigorously for 15 s, kept at RT for 5 min, then centrifuged at 12K rpm at 4^0^ C for 15 min. The cleared aqueous layer was collected to a new 1.5 ml Eppendorf tube and RNA was further extracted following the Qiagen RNeasy kit protocol (cat# 74134, Qiagen).

### Expression profiling using NanoString® nCounter

NanoString-based expression profiling was performed as described previously (23). Briefly, total RNA isolated from in vivo samples was used for hybridization with a custom NanoString probe set (Table S1). For kidney samples, 80 ng of total RNA was used per reaction, whereas 3.5 µg of total RNA was used for brain samples. RNA and probe set mixes were hybridized at 65^0^ C for 18 hr according to the manufacturer’s protocol. Following hybridization reaction, samples were proceeded to nCounter prep station and samples were scanned on an nCounter digital analyzer. nCounter .RCC files for each sample were imported into nSolver software to evaluate the quality control metrics. Background subtraction was performed using negative control probes to establish a background threshold, which was then subtracted from the raw counts. The resulting background subtracted total raw RNA counts underwent a two-step normalization process. First normalized against the highest total counts from the biological triplicates and then to the wild type samples. The statistical significance of changes in gene expression was determined using Benjamini-Hochberg method with a cut-off FDR of 0.1 and a ±2-fold change in expression.

### In vitro RNA Seq Methods and analysis

Total RNA (>2µg per sample) was submitted to Azenta Life Sciences for standard RNA-Seq next-generation sequencing. The RNA samples were quantified using Qubit 3.0 Fluorometer (Life Technologies, Carlsbad, CA, USA) and RNA integrity was checked using Agilent TapeStation 4200 (Agilent Technologies, Palo Alto, CA, USA). RNA sequencing libraries were prepared using the NEBNext Ultra II RNA Library Prep Kit for Illumina using manufacturer’s instructions (NEB, Ipswich, MA, USA). Briefly, mRNAs were initially enriched with Oligod(T) beads. Enriched mRNAs were fragmented for 15 minutes at 94°C. First strand and second strand cDNA were subsequently synthesized. cDNA fragments were end repaired and adenylated at 3’ends, and universal adapters were ligated to cDNA fragments, followed by index addition and library enrichment by PCR with limited cycles. The sequencing library was validated on the Agilent TapeStation (Agilent Technologies, Palo Alto, CA, USA), and quantified by using Qubit 3.0 Fluorometer (Invitrogen, Carlsbad, CA) as well as by quantitative PCR (KAPA Biosystems, Wilmington, MA, USA). The sequencing libraries were multiplexed and clustered onto a flowcell on the Illumina NovaSeq instrument according to manufacturer’s instructions. The samples were sequenced using a 2×150bp Paired End (PE) configuration. Image analysis and base calling were conducted by the NovaSeq Control Software (NCS). Raw sequence data (.bcl files) generated from Illumina NovaSeq was converted into fastq files and de-multiplexed using Illumina bcl2fastq 2.20 software. One mis-match was allowed for index sequence identification. Paired-end Illumina sequence read files were evaluated for quality and the absence of adaptor sequence using FastQC (https://www.bioinformatics.babraham.ac.uk/projects/fastqc/). Read files were mapped to C. albicans reference genome SC5314 v68 (FungiDB) using samtools-1.16.1 and gene transcript expression was quantified using FeatureCounts v2.0.1. Differential expression fold change, Wald test p values, and Benjamini-Hochberg adjustment for multiple comparisons were determined using DESeq2. Principle component analysis was performed on regularized log transformed gene counts to confirm the absence of batch effects.

### Measurement of brain concentrations of cytokines and myeloperoxidase (MPO) activity

For the quantification analysis of cytokine and chemokine protein concentrations in the whole brain, mice were infected intravenously with *C. albicans* with WT, *ece1*ΔΔ mutant, *ahr1*ΔΔ mutant, or *ece1*ΔΔ *ahr1*ΔΔ double mutant. Twenty-four hours post-infection, the brains were harvested, weighed, and homogenized in PBS and a protease inhibitor cocktail (Sigma). The organ homogenates were clarified by centrifugation, aliquoted, and stored at -80°C until use. The supernatants were clarified, and concentrations of IL-1α, IL-1β, CXCL1, and CXCL2 were quantified using a Luminex Magnetic bead array (R&D Systems). MPO levels were measured by enzyme immunoassay (Hycult Biotech) following the manufacturer’s protocol.

### Isolation of immune cells from *C. albicans* infected brain tissue

Briefly, 5 x 10^5^ CFUs were injected intravenously into female BL6 mice (2 per group, 6 to 7 weeks old, Jax). At 24hr post-infection, mice were anesthetized, and brains were harvested following trans-cardiac perfusion with ice cold PBS to remove circulating blood cells. The brains were collected into a petri dish and minced into small pieces using sterile razor blades and transferred to 15ml conical tubes containing digestion buffer composed of HBSS with calcium and magnesium (Gibco) supplemented with collagenase D (500 mg; Roche) and DNase I (100 mg; Roche). Samples were incubated for 30 minutes at 37^0^ C with gentle rocking, then collected in 6 well plates and triturated with a plunger and collected into 15ml tubes. Specifically, 2.5ml of ice-cold RP10 buffer (RPMI 1640; Gibco) supplemented with 12% heat inactivated fetal bovine serum (FBS; Gibco) and 1% penicillin-streptomycin was added, and cells were pelleted at 310g for 5 min at 4^0^ C. The supernatant was removed carefully, and the pellets were resuspended in 3ml of HBSS+ solution (HBSS w/o Ca and Mg + 2mM EDTA + 0.5% BSA). The cells were gently triturated 3 times and filtered sequentially through 100µm and 70µm cell strainers to obtain a single cell suspension. The cells were pelleted at 310g for 5 min at 4^0^ C and resuspended in 6ml of 20% room temperature Percoll®. The samples were centrifuged at 310g for 20 min at 4^0^ C with low deceleration. The myelin layer and supernatant were carefully aspirated, and the cells were resuspended in HBSS+.

### Flow Cytometric quantification of brain neutrophils

Following Percoll® cleanup, cells were resuspended in 500 µl of HBSS+ and split into round bottom 96 well plate (250 µl/well). Cells were pelleted at 310g for 5 min at 4°C with low deceleration set at 8 and incubated with purified rat anti-mouse CD16/CD32 (BD Biosciences) to block Fc receptor for 10 min on ice. Cells were incubated for 30 min at 4^0^ C in the dark with the following antibodies: PE conjugated anti-mouse CD11b (eBioscience); FITC conjugated anti-mouse CD45 (eBioscience), and PerCP-eFluor 710 conjugated anti-mouse Ly-6G (eBioscience). Fluorescence minus one (FMO) controls were included to accurately set neutrophil gates during flow cytometry. After antibody incubation, cells were pelleted and washed with HBSS+ and resuspended in 250 µl HBSS+ with LIVE/DEAD Fixable Orange (602) dye (Invitrogen) per manufacturer instructions (1:1000). Cells were incubated for 30 min at 4°C in the dark, then cell fluorescence was acquired on an Attune NxT flow cytometer with CytKick autosampler. Data was analyzed in Attune NxT software version 6.2.3269.1.

### Software

Graph Pad prism (V. 10.6.0) was used to plot data and to perform the statistical tests.

## Supplementary Material

### Supplementary Figure Legends

**Figure S1.**
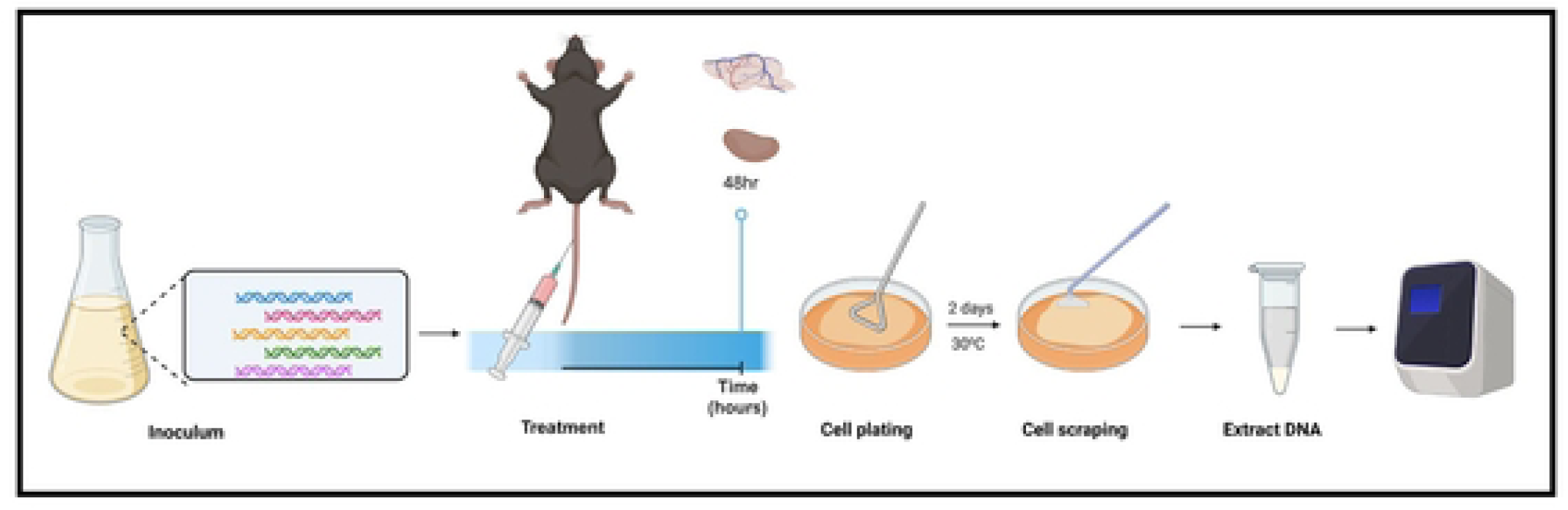
Schematic of workflow for primary screen.

**Figure S2.**
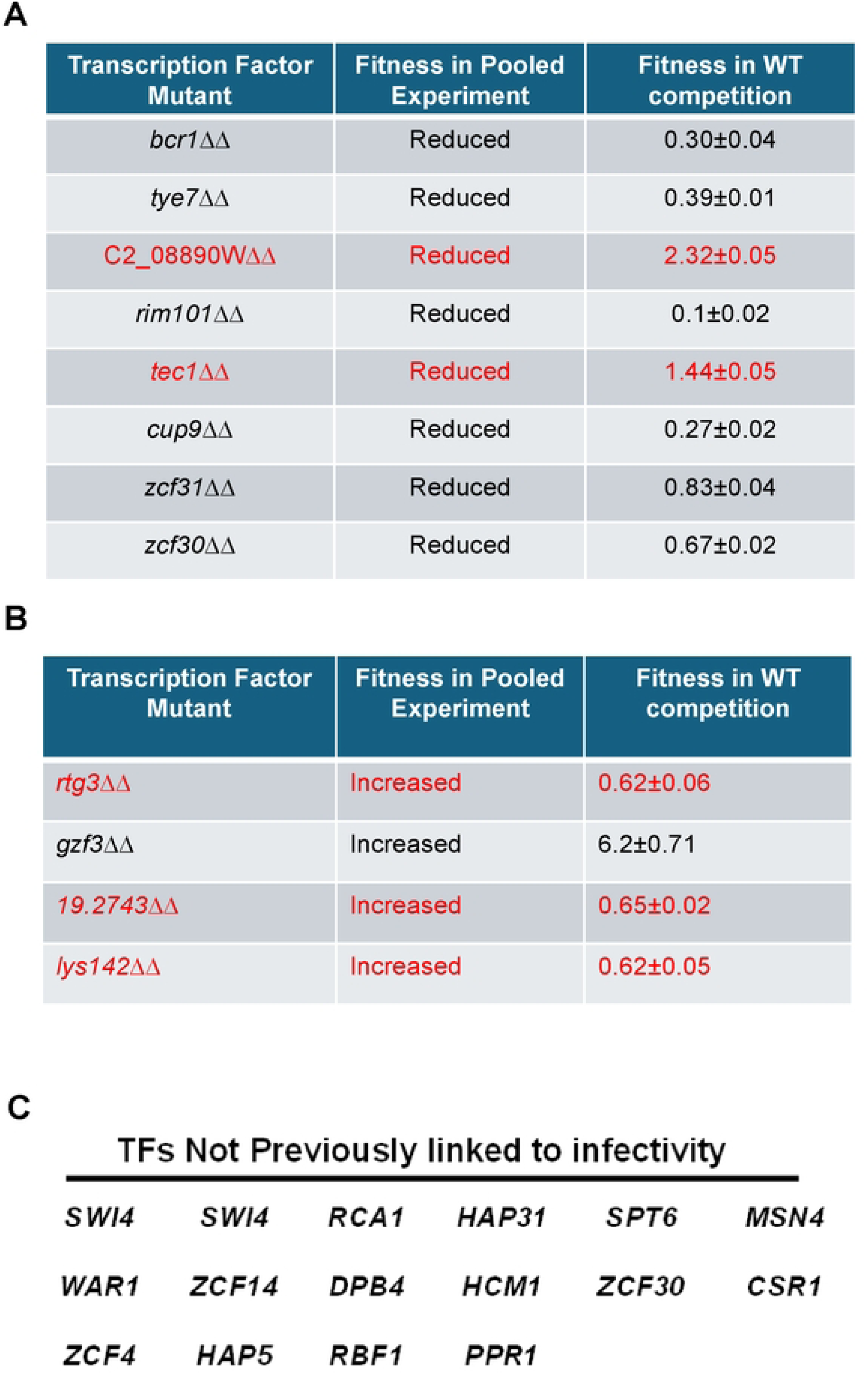
Validation of primary screening hits. Results of competition experiments between mutant and WT for selected genes with decreased (A) and increased (B) fitness in the brain. C. List of hits that had not been previously linked to *C. albicans* virulence.

**Figure S3.**
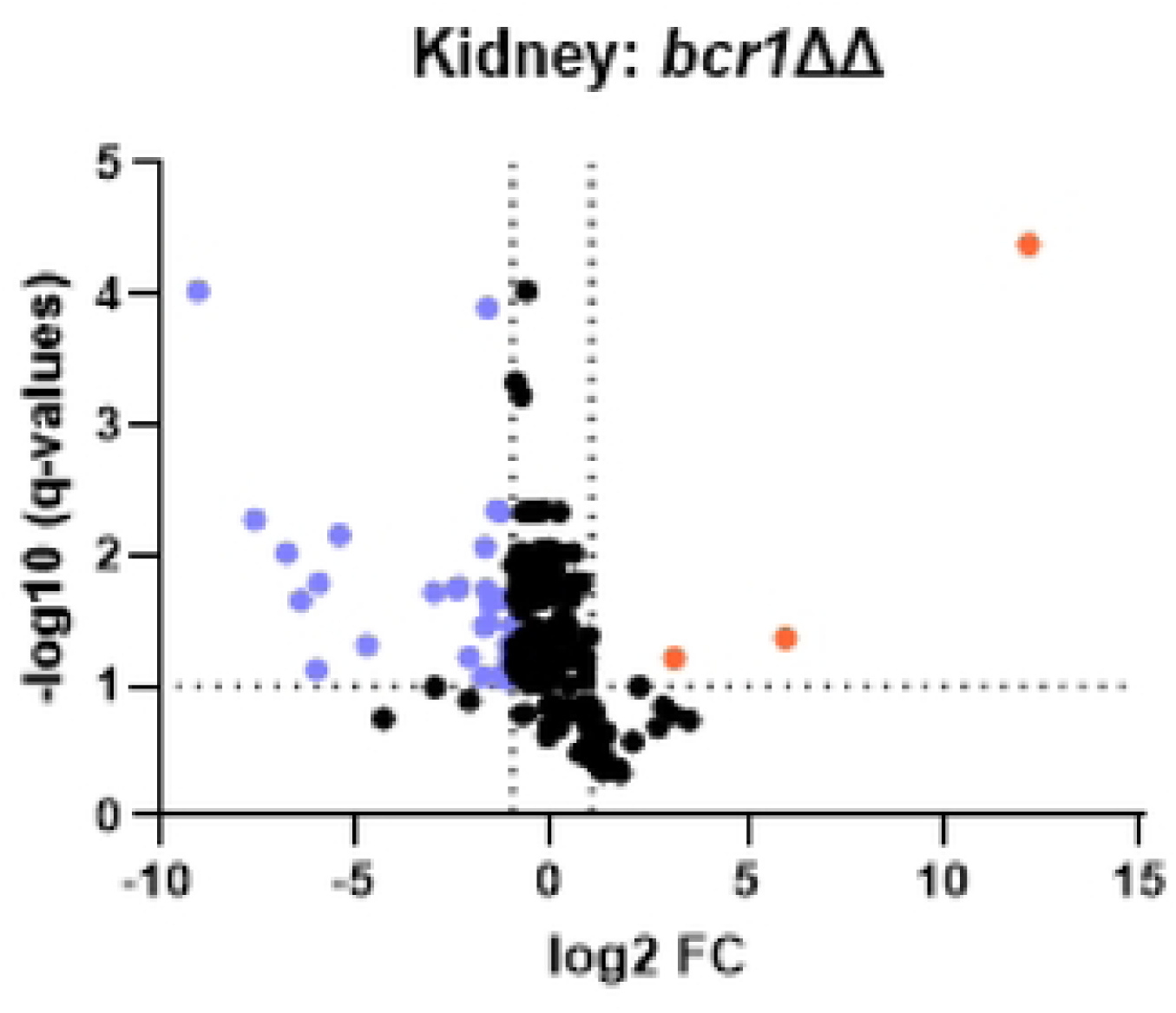
Expression profile of the *bcr1*ΔΔ mutant in infected kidney tissue. Volcano plot of the transcription profile of the *bcr1*ΔΔ mutant in brain tissue using Nanostring nCounter technology and a probe-set of 155 environmentally responsive genes. Kidney tissue was harvested 48hr post-infection with WT and the *bcr1*ΔΔ mutant (n=3 mice per strain). Purple genes are down regulated and red are up-regulated (log2 FC ± 1; FDR <0.1 using Benjamin Hochberg).

**Figure S4.**
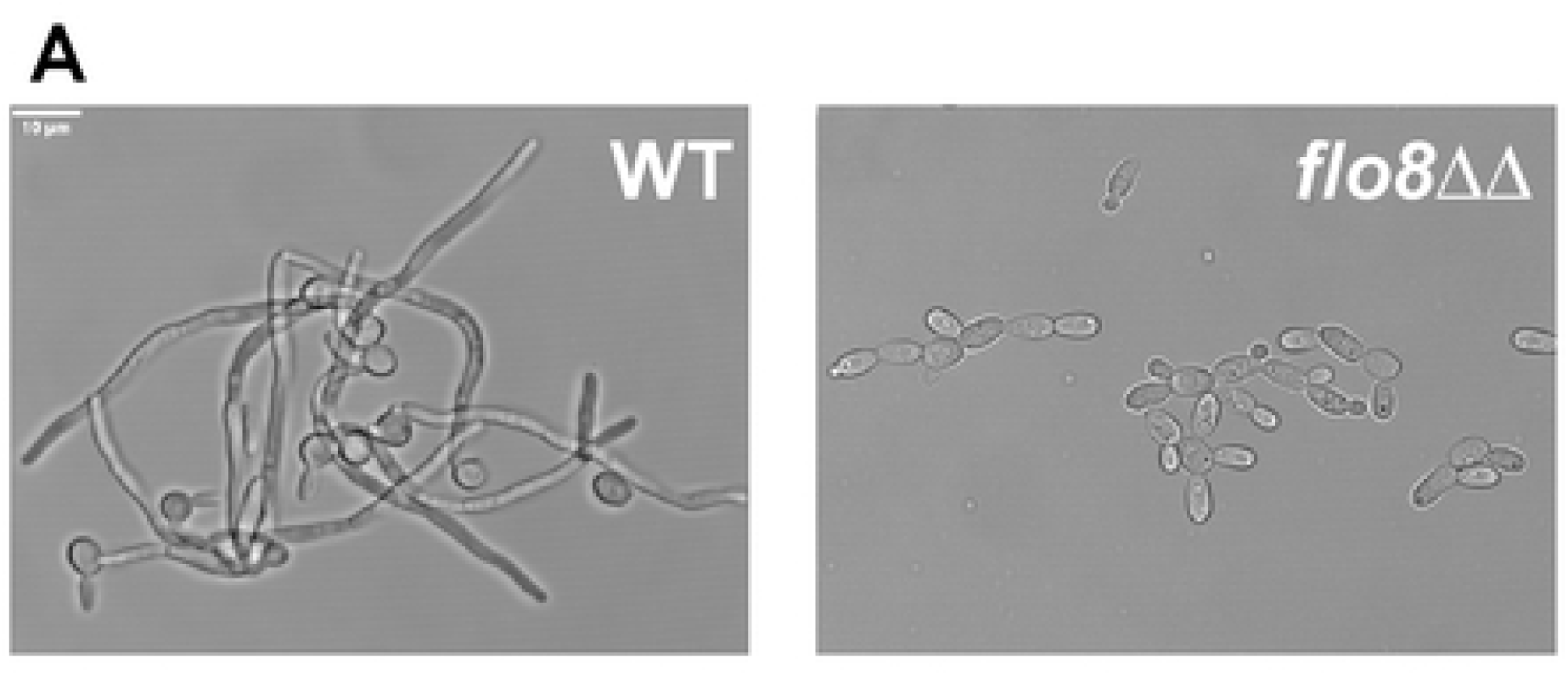
The *flo8*ΔΔ mutant does not filament in vitro. Micrographs of WT and the *flo8*ΔΔ mutant after hyphal induction in RPMI medium with 10% bovine calf serum for 4hr at 37°C.

**Figure S5.**
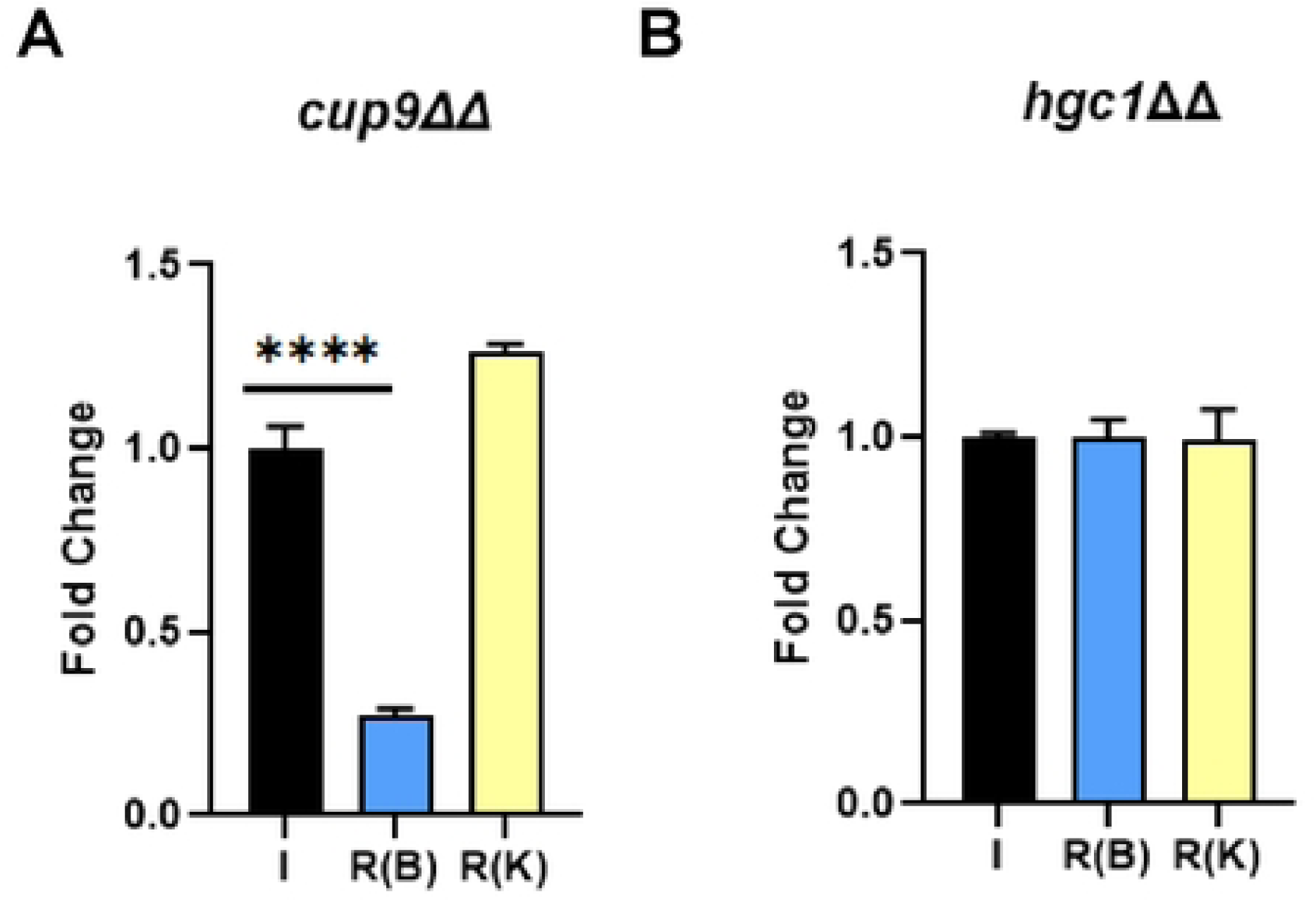
Competitive fitness of the *cup9*ΔΔ and *hgc1*ΔΔ mutants. A 1:1 mixture of the *cup9*ΔΔ (A) or the *hgc1*ΔΔ mutants and WT were used to inoculate *il1r*^-/-^ mice (n = 3). The distribution of the strains in inoculum (I) and that recovered from brain R(B) and kidney R(K) was determined using barcodes as described in materials and methods. The fold change of recovered to inoculum (R/I) is indicated by bars with standard deviation indicated by error bars. Statistical significance determined by Student’s t test. **** p <0.0001.

### Supplementary Tables

**Table S1. Summary of primary screening data.**

**Table S2. Nanostring expression profile of *bcr1*ΔΔ mutant in brain and kidney tissue 24hr post infection.**

**Table S3. RNA seq-based expression profile of the *flo8*ΔΔ mutant after 4hr hyphal induction in RPMI supplemented with 10% serum at 37°C.**

**Table S4. Table of strains used in this study.**

**Table S5. Table of oligonucleotides used in this study.**

